# Research data management for multimodal and multiscale focal epilepsies: From clinical acquisition to reproducible analysis pipelines

**DOI:** 10.64898/2026.12.22.775984

**Authors:** Mastaneh Torkamani-Azar, Henri Eronen, Jenni Kyyriäinen, Ekaterina Paasonen, Anssi Pelkonen, Mireia Gomez-Budia, Adriana Della Pietra, Omar Narvaez, Vera Lezhneva, Polina Abushik, Nataliia Novosolova, Liudmila Saveleva, Fateme Ghasemi, Luca Giudice, Yawu Liu, Juhana Hakumäki, Antti Huotarinen, Leena Jutila, Tuomas Rauramaa, Arto Immonen, Henna-Kaisa Jyrkkänen, Ville Leinonen, Tarja Malm, Alejandra Sierra, Olli Gröhn, Reetta Kälviäinen, Kuopio Epilepsy Center Epilepsy Surgery Group, Jussi Tohka

## Abstract

Multimodal epilepsy research combines clinical observations and in vivo imaging with ex vivo imaging, electrophysiology, histopathology, microscopy, proteomics, single-nucleus RNA sequencing, and spatial transcriptomics of resected human brain tissue. Reproducible integration requires preservation of traceable links across clinical centers and research environments.

We implemented and evaluated a research data management (RDM) framework for multimodal and multiscale focal epilepsy research across Kuopio University Hospital (KUH) and University of Eastern Finland (UEF). Aligned with the epilepsy care pathway, it links pseudonymized clinical phenotypes, surgical events, tissue provenance, research acquisitions, standardized data, and computational outputs. Four components support linked data organization, clinical-research documentation, workflow management, and documented computational pipelines and processing provenance. Five design principles govern data protection, persistent provenance, FAIR (Findable, Accessible, Interoperable, Reusable) stewardship and semantic interoperability, reproducible computation, and modality-specific quality control (QC) with human verification. Brain Imaging Data Structure (BIDS) conventions are applied where appropriate while instrument-native data and documented local conventions are preserved.

By 1 May 2026, the framework managed data from 35 patients undergoing temporal or extratemporal resections in epilepsy surgery and 33 healthy volunteers. Data coverage was tracked separately from technical QC and downstream analysis eligibility. Evaluations characterized traceability across implemented workflows, identified modality-dependent gaps in machine-readable linkage, and marked inconsistencies between source and standardized representations for review. Cross-cohort harmonization yielded a 42-variable analysis-oriented schema retaining source values and mappings. The framework supports reproducible multimodal analysis through reusable metadata, specifications, and workflows shared via GitHub without releasing controlled participant-level data.

## 1 Introduction

Epilepsies are heterogeneous neurological disorders with diverse and sometimes interacting etiologies, seizure types, syndromes, multimorbidity, and treatment trajectories (Lhatoo et al., 2020) (Deleu et al., 2025) (Specchio et al., 2026). Developing effective interventions may therefore require accounting for degeneracy, whereby structurally different combinations of subcellular, cellular, network, and systems-level mechanisms can converge on similar pathological states (Stöber et al., 2023). Current epilepsy research priorities increasingly depend on integrating complementary information across these scales: improved surgical decision-making, biomarker discovery, precision approaches, and data-driven prediction all require well-characterized and harmonized clinical and research data (Lhatoo et al., 2020)(Tchaicha et al., 2026).

Epilepsy research illustrates a scale-depth trade-off: unimodal genetic, imaging, and electrophysiology resources contain hundreds to tens of thousands of participants (Whelan et al., 2018) (Taylor et al., 2025) (Stevelink et al., 2023) (Sun et al., 2025), while deeply paired datasets integrating multiple measurements within the same individual remain substantially smaller and less common (Maharathi et al., 2023)(Imtiaz et al., 2026). Human epilepsy surgery provides an unusually information-rich setting for within-participant multimodal and multiscale integration. A single participant may contribute longitudinal clinical information, electrophysiology, diagnostic and advanced-protocol *in vivo* neuroimaging, surgical planning and intraoperative localization, postoperative histopathology and outcomes, and experimental measurements from resected tissue spanning electrophysiology, *ex vivo* imaging, microscopy, histology, transcriptomics, proteomics, and related molecular assays (Maharathi et al., 2023)(Kyyriäinen et al., 2026). The resulting data exhibit several long-recognized characteristics of complex health data, captured by the six-V framework (Andreu-Perez et al., 2015). In tissue-based epilepsy research, these challenges arise as measurements are generated at different time points and spatial scales; tissue availability depends on the surgical procedure; and individual specimens undergo successive dissection, allocation, processing, and acquisition. Provenance must also be preserved across heterogeneous clinical, laboratory, and computational systems that do not necessarily share a common platform (Curcin et al., 2014). The challenge is therefore not simply to collect more modalities, but to preserve their clinical, anatomical, temporal, and specimen context as data move across hospital, laboratory, and computational environments (Kyyriäinen et al., 2026). Realizing the scientific potential of these deeply characterized multimodal *and* multiscale datasets requires interoperable linkage and provenance across clinical context, surgical events, biological tissue, experimental acquisitions, subsequent data and computational derivatives (Poline et al., 2022) (Josephson et al., 2024) (Maharathi et al., 2023). Lack of proper consideration of heterogeneous acquisitions, governance, missing modalities, and asynchronous data availability may limit the development and validation of emerging multimodal AI in healthcare (Azarfar et al., 2025).

These challenges place research data management at the center of multimodal data integration. Research data management (RDM) encompasses planning, organization, documentation, storage, preservation, and controlled reuse of data throughout the research lifecycle (Schmidt et al., 2024). Existing approaches address complementary parts of this problem. Clinical RDM frameworks have emphasized structured longitudinal information, multimodal integration, access control, usability, and governance for sensitive patient data within healthcare research environments (Ohta et al., 2024) (Schweinar et al., 2024). In research neuroscience, FAIR principles, community standards, and dedicated platforms support standardized data description, multimodal curation, collaboration, computation, and reuse (Wilkinson et al., 2016) (Gorgolewski et al., 2016) (Poline et al., 2022)(Goldblum et al., 2025). In epilepsy surgery research, Demuru et al. (2022) demonstrated a practical BIDS-based workflow for organizing intraoperative and long-term intracranial EEG recordings, incorporating pseudonymization, recording annotations, and surgical resection-related electrode localization (Demuru et al., 2022). Together, these developments reflect a broader recognition: interoperability across modalities and scales requires coherent data descriptions and standards rather than accessibility alone (Poline et al., 2022). Within epilepsy, International League Against Epilepsy (ILAE) Big Data initiatives have similarly identified heterogeneous clinical, imaging, electrophysiological, genomic, pathological, and surgical data, fragmented terminology, and distributed infrastructures as major challenges for systematic integration and reuse (Lhatoo et al., 2020)(Josephson et al., 2024). More broadly, reuse of health research data remains constrained by technical, organizational, governance, cultural, and incentive-related barriers even when data have already been collected (Gehrmann et al., 2023)(Waithira et al., 2026). Recent proposals for common data elements in preclinical studies of epilepsy electrophysiology further illustrate that reproducibility depends on consistent documentation of acquisition parameters, analytical definitions, reporting practices, and biological context (Wang et al., 2026). Such modality-specific requirements complement broader RDM standards by specifying the information needed to interpret measurements across experimental settings. Representative differences among clinical and multimodal RDM approaches relevant to the present implementation are summarized in Table 1, focusing on setting, integration model, clinical-to-tissue linkage, standards and provenance, and distinguishing scope.

**Table 1.** Representative clinical and multimodal RDM approaches and research-data infrastructures relevant to the present implementation. Table includes comparison of selected approaches according to primary setting, integration model, clinical-to-tissue linkage, standards and provenance, and distinguishing implementation scope.

| **Approach** | **Primary setting** | **Integration model** | **Clinical/tissue linkage** | **Standards/provenance** | **Distinguishing scope** |
|---|---|---|---|---|---|
| **Schweinar *et al.* (2024), Jena University Hospital (Schweinar et al., 2024)** | Hospital-based clinical neuroscience; multimodal and longitudinal data collected by researchers involved in active patient care | Locally deployable database concept with a unified data matrix and user-facing interface; supports local/small-scale and shared-network use | Longitudinal participant-level clinical records and multimodal clinical parameters; a surgery-to-specimen or tissue-processing hierarchy is not a focus of the reported model | FAIR- and GDPR-oriented; HL7 CDA interoperability; extensive metadata, persistent identifiers, clinical terminologies, role-based access, and real-time data validation | Reduces technical complexity for clinician-led, local RDM while supporting structured capture, anonymization, aggregation, and export of heterogeneous longitudinal clinical data |
| **Ohta *et al.* (2024), MeDIA (Ohta et al., 2024)** | Multicenter and multistudy clinical research in atopic dermatitis, spanning heterogeneous clinical and omics data | Generic collect–cleanse–integrate data-management flow coupled to MeDIA for integrated browsing, visualization, and analytical subset extraction | Participant-centered integration across heterogeneous study data; common identifiers and sampling dates support alignment across sources; a surgical tissue lifecycle is not part of the reported use case | Emphasizes unified terminology, identifiers, sampling dates, data cleansing, and reproducible integration practices; execution-level computational provenance is not a central focus | Reduces analyst preprocessing burden and supports retrieval of analysis-ready subsets across heterogeneous clinical studies |
| **Goldblum *et al.* (2025), Pennsieve (Goldblum et al., 2025)** | General and translational neuroscience, from individual research groups to large multicenter consortia | Scalable cloud platform combining private workspaces, file management, metadata graphs, APIs, computational integration, curation, and public data publication | Supports linked clinical, imaging, time-series, and molecular data through flexible metadata graphs; no dedicated prospective surgery-to-specimen hierarchy is described | FAIR-oriented publishing; flexible metadata schemas; versioned datasets and DOIs; upload manifests, timestamped activity logs, access governance, curation, automated/manual validation, and versioned provenance histories | Large-scale collaborative neuroscience infrastructure emphasizing multimodal management, metadata curation, scalable analysis, governance, publication, and reuse |
| **Maharathi *et al.* (2023), INTUITION (Maharathi et al., 2023)** | Human epilepsy surgery, clinical decision support, and discovery research | Dedicated integrated informatics platform combining electronic health records, co-registered EEG and neuroimaging, surgical tissue, histology, omics, and tissue inventories | Strong spatial linkage: surgically resected tissue is mapped to brain location and co-registered with EEG/MRI, allowing histological and molecular attributes to be related to imaging and electrophysiology | Standardized spatial co-registration; tissue and sample inventory; application-level history logging of data creation/modification; formal cross-system provenance standards are not the primary emphasis | Closest epilepsy-specific comparator: integrates clinical and multimodal research data within one platform; reported challenges include manual processing, siloed source systems, heterogeneous multisite data, and future federation |
| **Human Intracerebral EEG Platform (HIP) (Ciumas et al., 2026)** | Multicenter epilepsy and neuroscience research using sensitive intracerebral EEG and associated neuroimaging | Cloud-based Trusted Research Environment with private and collaborative workspaces, integrated analysis tools, and formal multicenter governance | Links iEEG with MRI/CT, electrode localization, clinical metadata, and semiology; physical specimen transformation and downstream tissue assays are not the primary focus | BIDS-iEEG; automated validation; FAIR alignment; role-based controlled access; formal data-sharing agreements; governed secure processing | Dedicated environment for reproducible multicenter sharing and analysis of sensitive iEEG and neuroimaging data; implemented across 34 institutions and 10 collaborative projects |
| **EpiBiomarker clinical-research RDM framework (current work)** | Prospective focal drug-resistant epilepsy surgery with multimodal and multiscale tissue research across university-hospital and university environments | Distributed RDM framework aligned with the clinical care pathway; retains hospital source systems, REDCap, secure university research storage/computing, and modality-specific laboratory workflows rather than consolidating them into one platform | Explicit linkage across consecutive chain of participant, surgical event, tissue specimen, slice allocation, acquisition, source data, standardized representation, derivative, and analysis run including neuronavigation, pathology, and longitudinal outcome context. Integration of clinical EEG and *ex vivo* electrophysiology using a similar pipeline of harmonization and image-guided spatial orientation is currently under development. | BIDS where applicable; instrument-native source preservation; documented project-specific conventions; OPD/AHS semantic layers; version-controlled computational workflows and run-level provenance; modality-specific QC and governance controls | Preserves governance, linkage, and provenance across existing clinical, tissue, laboratory, and computational interfaces while separating controlled participant-level data from reusable metadata, specifications, and workflows |

***Note.*** AHS: Analysis-oriented harmonization schema; API: Application programming interface; BIDS: Brain Imaging Data Structure; CDA: Clinical Document Architecture; DOI: Digital Object Identifier; FAIR: Findable, Accessible, Interoperable, Reusable; GDPR: General Data Protection Regulation; iEEG: Intracranial electroencephalography; MRI: Magnetic resonance imaging; OPD: Operational project dictionary. QC: Quality control. The comparison reflects the scope emphasized in the cited publications and is intended to position complementary approaches rather than provide a feature-by-feature benchmark. A function described as not reported or not emphasized should not be interpreted as unsupported by the underlying system.

However, these approaches primarily address specific layers of the research lifecycle, while less attention has been given to the operational interfaces connecting clinical governance, surgical events, physical tissue transformations, heterogeneous laboratory acquisitions, standardized research data, and computational analysis. Clinical RDM studies have shown that sensitive longitudinal data require controlled access, pseudonymization, validation, and practical integration with constrained institutional infrastructure, while modality-specific RDM guidance similarly identifies proprietary formats, nonstandard metadata, and data-transfer and conversion requirements as recurring barriers to interoperability (Schweinar et al., 2024) (Schmidt et al., 2024). Standardized organization also does not by itself guarantee semantic interpretability or complete computational provenance: recent work has demonstrated uneven software-interpretable metadata even within BIDS-organized datasets and the continuing need to preserve identifiable inputs, software versions, parameters, and outputs for reproducible processing (Xu, 2026) (Zhao et al., 2024).

In our prospective tissue-based research, these interface problems extend further. A resected specimen may be subdivided into adjacent slices allocated to different experiments, requiring its anatomical and procedural relationships to remain traceable across subsequent acquisitions (Kyyriäinen et al., 2026). Data acquisition (DAQ) systems and software may additionally require instrument-native filenames or directory structures to remain unchanged, while harmonization across independently organized cohorts may require common analytical variables without erasing clinically meaningful source distinctions. These observations motivated an RDM design in which source information is preserved, linkage and provenance are represented explicitly, and standardization is introduced at the data layer where it is technically and semantically appropriate.

We therefore implemented and evaluated an RDM framework for prospective multimodal and multiscale research in focal drug-resistant epilepsy at Kuopio University Hospital and the University of Eastern Finland. We designed this framework to preserve verifiable linkage and provenance across clinical and surgical information, resected tissue and experimental acquisitions, and computational derivatives without requiring a single centralized database or uniform replacement of established modality-specific workflows. Implemented across epilepsy care, neurosurgery, pathology, neuroimaging, and research laboratories at Kuopio University Hospital and the University of Eastern Finland, this RDM framework combines governed clinical-to-research information transfer with a multimodal research repository, source-preserving data organization, semantic harmonization, and reproducible computational workflows. We characterized deployment through multimodal data coverage and evaluated implementation across five domains: linkage integrity, metadata and semantic integrity, structural and technical validity, computational provenance, and governance implementation. The clinical-to-tissue workflow and individual experimental applications have been reported separately (Kyyriäinen et al., 2026) (Pelkonen et al., 2026). The contribution examined here is the RDM implementation connecting these activities and separating reusable metadata, specifications, and workflows from controlled participant-level data.

## 2 Materials and methods

In this section, we introduce clinical-research settings and participant recruitment (section 2.1), followed by components, design principles, and operational terminology for our implemented RDM framework (section 2.2). We then present the multimodal repository and the workflow linking clinical context, surgical tissue, research acquisitions, and analysis workflow as well as data organization, linkage, and provenance (section 2.3), documentation, workflow coordination, and data governance (section 2.4), and semantic metadata harmonization (section 2.5). The section ends with an overview of computational provenance and reproducible analysis pipelines (section 2.6) and criteria for quality control and assessment of framework validation (section 2.7).

### 2.1 Clinical-research setting and participant recruitment

The Kuopio Epilepsy Center at Kuopio University Hospital (KUH; Wellbeing Services, County of North Savo, Finland) is a fourth-level epilepsy center within Finland epilepsy care model and a full member of the European Reference Networks for rare and complex epilepsies (EpiCARE) (Kälviäinen et al., 2025). Pediatric and adult patients with drug-resistant epilepsies (DRE) who are evaluated at this center are offered participation at the EpiBiomarker study (Saarela et al., 2026). Subject to positive consents, clinical information generated during routine epilepsy care and presurgical evaluation from these participants are compiled at the electronic data capture (REDCap) database of EpiBiomarker study hosted at the University of Eastern Finland (UEF; Kuopio, Finland) (Harris et al., 2019). This collaborative research is realized through established ethical, legal, and institutional governance in place between the KUH -hereafter known as the University Hospital and UEF -the University.

Since 2022, we have recruited patients with focal drug-resistant epilepsies from the larger EpiBiomarker study into a prospective research program collecting multimodal and multiscale data. These patients, hereafter referred to as the *EpiBiomarker multimodal surgical subcohort*, have undergone extensive multidisciplinary presurgical evaluation and been operated at the Kuopio University Hospital (Kyyriäinen et al., 2026). In this context, the scope of the present RDM framework is distinct from the routine clinical data collection at a hospital. This framework focuses on research-specific data and materials acquired in addition to the standard clinical workup and presurgical evaluations and on their integration with the corresponding clinical information. Participants, or their legal guardians where applicable, provide separate written informed consents for research use of surgically resected tissue and, for participants 18 years or above, acquisition of additional, research-protocol preoperative magnetic resonance imaging (MRI). Healthy volunteers as well are recruited for corresponding MRI protocols and development of reference imaging measures. Thus, acquisition of research-protocol MRI, handling of research-specific tissue, or downstream analysis of experimental multimodal research data acquired from these resected specimens are not part of the routine diagnostic workup. The separately recruited healthy volunteers contributed reference imaging data and were not part of the surgical subcohort.

The patient study and recruitment of healthy volunteers were approved by the Ethics Committee of Kuopio University Hospital under protocols 128/2015 (21 April 2015) and 134/2023 (23 May 2023), respectively. The study information and consent procedures were updated in 2018-2019 in compliance with the EU General Data Protection Regulation (GDPR) and in 2022 after addition of the research-protocol preoperative MRI for participants aged 18 and above (Kyyriäinen et al., 2026). This protocol was additionally approved by the Finnish Medicines Agency for patients (FIMEA/2022/006104) and healthy volunteers (FIMEA/2023/004206).

The RDM framework follows the preoperative, intraoperative, and postoperative epilepsy care pathway while extending into research-specific activities (Fig. 1). These include novel imaging sequences developed for research discoveries, coordinated surgical tissue collection, multimodal laboratory investigations, and longitudinal follow-up. The framework preserves the clinical, anatomical, and temporal context linking these activities and their resulting data.

**Fig. 1.**
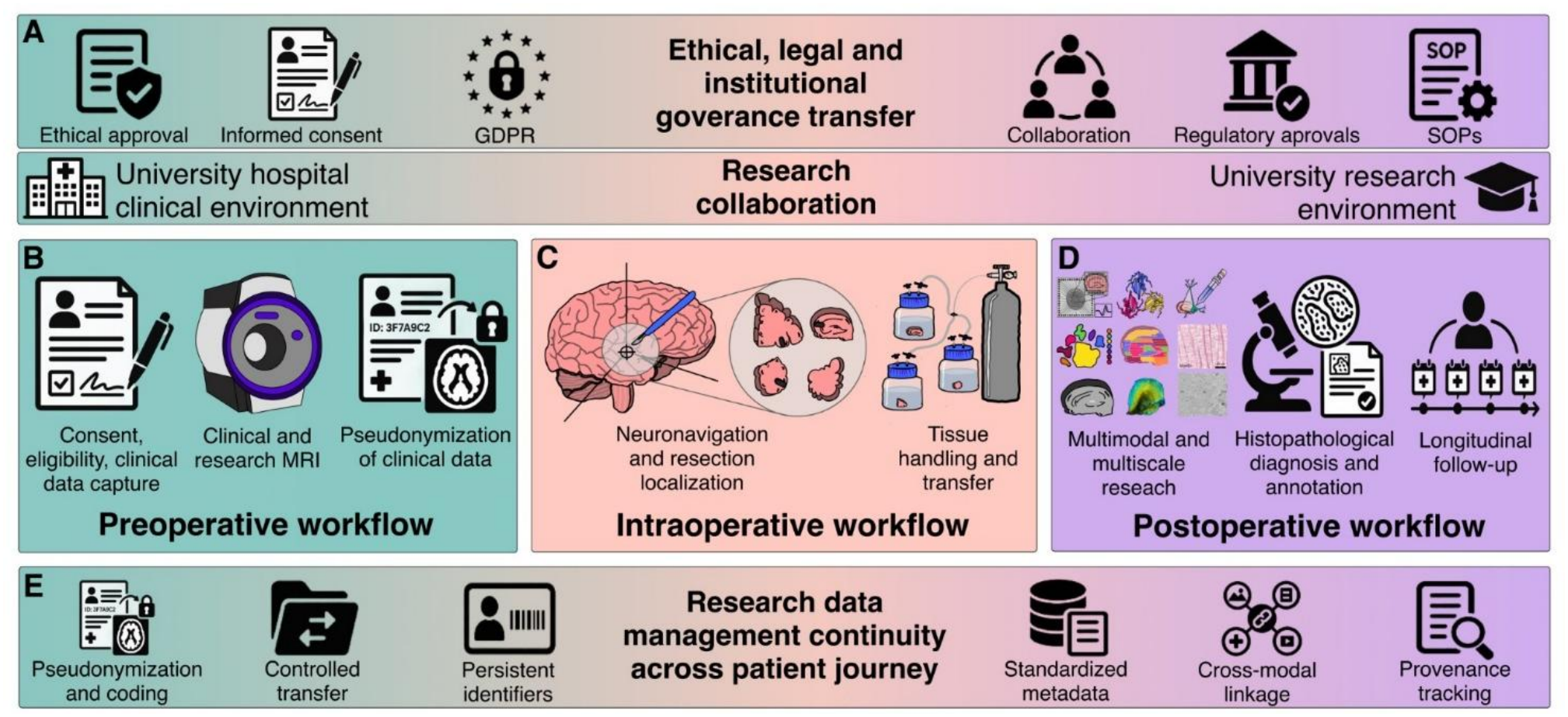
Governance-enabled clinical-research workflow for multimodal epilepsy data acquisition, harmonization, and reuse. (A) Ethical approvals, consent, institutional data-management and protection plans, access controls, transfer agreements, and standard operating procedures govern collaboration between Kuopio University Hospital and the University of Eastern Finland. (B-D) Preoperative investigations include clinical structural and functional MRI and research-protocol MRI (including 3D structural MRI, resting-state fMRI, magnetic resonance encephalography (MREG), multidimensional MRI (MD-MRI), and relaxation along the fictitious field 4 (RAFF4)). Intraoperative neuronavigation supports localization, tissue orientation, and transfer of resected cortical, hippocampal, amygdalar, or tumor specimens. Postoperative laboratory investigations include *ex vivo* MRI, microelectrode array and patch-clamp electrophysiology, organotypic cultures, histopathology and immunohistochemistry, electron microscopy, single-nucleus RNA sequencing, spatial transcriptomics, and proteomics. Clinical follow-up provides longitudinal outcomes. (E) Across these activities, RDM supports documented acquisitions, pseudonymization, controlled transfer, standardized metadata, quality control, version-controlled analyses, and provenance linking clinical events, specimens, experimental acquisitions, and computational outputs.

### 2.2 Research data management: Components and design principles

The RDM framework is built around a multimodal epilepsy research repository that links pseudonymized clinical variables with research data. The implemented framework comprises four complementary components:

#### C1. Data organization and repository

Organization of minimized core clinical information and extensive multimodal research data into linked pseudonymized datasets;

#### C2. Documentation and coordination

Controlled documentation and communication of information across preoperative, intraoperative, and postoperative workflows, including time-stamped surgical, tissue-processing, and research events;

#### C3. Workflow management

Coordination of clinical-research and laboratory procedures using standard operating procedure (SOP), project-specific data organization and protection plans, metadata specifications, and harmonization procedures;

#### C4. Reproducible computational pipelines

Secure computing resources and documented computational workflows for unimodal and multimodal processing, with defined software environments, configurations, logs, quality-control records, and derivatives. These four components operate across the clinical-research workflow shown in Fig. 1 and are governed by five cross-cutting design principles.

#### P1. Data protection and governance

Processing under applicable GDPR, national regulations, institutional agreements, ethical approvals, data-minimization requirements, and role-based access controls;

#### P2. Persistent provenance

Preservation of relationships and state transitions across clinical events, surgical procedures, tissue processing and allocation, experimental acquisitions, source and standardized research objects, and computational derivatives while maintaining established clinical and modality-specific workflows and common data-governance requirements.

#### P3. Standards, FAIR stewardship, and semantic interoperability

Use of community standards such as Brain Imaging Data Structure (BIDS) where applicable (Gorgolewski et al., 2016), preservation of instrument source data where renaming or restructuring could disrupt software compatibility or provenance, documented project-specific conventions where established standards do not fully represent the required modalities or relationships, explicit metadata harmonization, and responsible sharing. FAIR principles guide the findability, interoperability, and reusability of metadata and research outputs with appropriate access-level controls for sensitive participant-level data (Wilkinson et al., 2016).

#### P4. Reproducible computation

Documented computational workflows with version tracking where implemented, open computational workflows with defined software environments, configurations, traceable inputs and outputs, and retained processing records;

#### P5. Quality control and verification

Modality-specific quality control (QC) together with defined human verification points for clinically, technically, or administratively ambiguous information. Acquisition and linkage status are recorded independently of technical quality control and downstream analysis eligibility. In other words, an acquired dataset remains represented in the RDM record irrespective of its subsequent biological findings.

Together, these components and principles define the RDM framework used for longitudinal integration across clinical, tissue, data, and analytical stages within existing hospital and university systems. Supplementary Table S1 (Online Resource 1) defines the operational terminology and data states used throughout the framework.

### 2.3 Research repository, data organization, linkage, and provenance

The multimodal research repository integrates a minimized set of pseudonymized clinical variables with diagnostic and research imaging, intraoperative neuronavigation and localization, surgically resected tissue, and multimodal experimental acquisitions (Fig. 1, B-D). A surgical event may yield no research tissue or multiple specimens from cortical, hippocampal, amygdalar, or tumor regions. Specimens may be allocated to electrophysiology, *ex vivo* MRI, microscopy, histology, and multiomics assays. *Data availability* consequently varies with consent, surgery, tissue availability, allocation, and modality-specific suitability (Kyyriäinen et al., 2026).

Within this framework, *linkage* denotes explicit, verifiable relationships among clinical records, surgical events, specimens, acquisitions, and research data objects (Supplementary Table S1). These relationships are established through persistent identifiers and documented provenance. Thus, linkage here does not refer to the conventional definition of matching across independent datasets (Eisinger-Mathason et al., 2025). Pseudonymous participant identifiers anchor surgical events (including re-surgery), while project-specific specimen identifiers preserve anatomical provenance and link to modality-specific acquisitions (Table 4).

As described by Kyyriäinen et al. (Kyyriäinen et al., 2026), resected specimens are dissected into adjacent slices allocated to wet laboratories for microstructural, cellular, and electrophysiological analyses. Slice positions and thicknesses are recorded in micrometers relative to a reference midpoint between adjacent slices. Accordingly, slice-allocation records link each slice to its parent specimen and document anatomical source, orientation, order, position, thickness, subdivisions, and assigned modality. Where available, photographs and three-dimensional surface captures (e.g., PolyCam) additionally document tissue state and orientation during dissection and processing. These records preserve anatomical and spatial relationships and support tracing experimental acquisitions to their source tissue. For most modalities, the provenance chain can be represented as (participant, surgical event, specimen, slice, acquisition, source data, standardized data, derivative, analysis run), retaining relationships and data transformations. Batch-based, multi-omics acquisitions may involve shared source datasets, requiring additional sample-to-batch linkage.

The access-controlled research data architecture distinguishes source acquisitions (*sourcedata*), standardized research representations (*rawdata*), computational *derivatives*, and version-controlled scripts (Fig. 2A). A minimized set of structured clinical variables is maintained for research use in REDCap out of the larger secure database of electronic data captures from extensive clinical variables (Harris et al., 2019). Approved clinical exports and instrument-native acquisitions are retained in *sourcedata*. Batch-based molecular acquisitions, including sequencing and proteomics, may be maintained separately in controlled modality-specific storage, with laboratory records and restricted crosswalks linking shared datasets to contributing specimens and participants. Standardized data follow BIDS where applicable or comply with documented project conventions with accompanying metadata. Computational *derivatives* are organized separately from source acquisition into participant-level, group-level unimodal, and multimodal outputs. *Scripts* run on approved institutional computing resources, limiting unnecessary duplication or transfer of sensitive data.

**Fig. 2.**
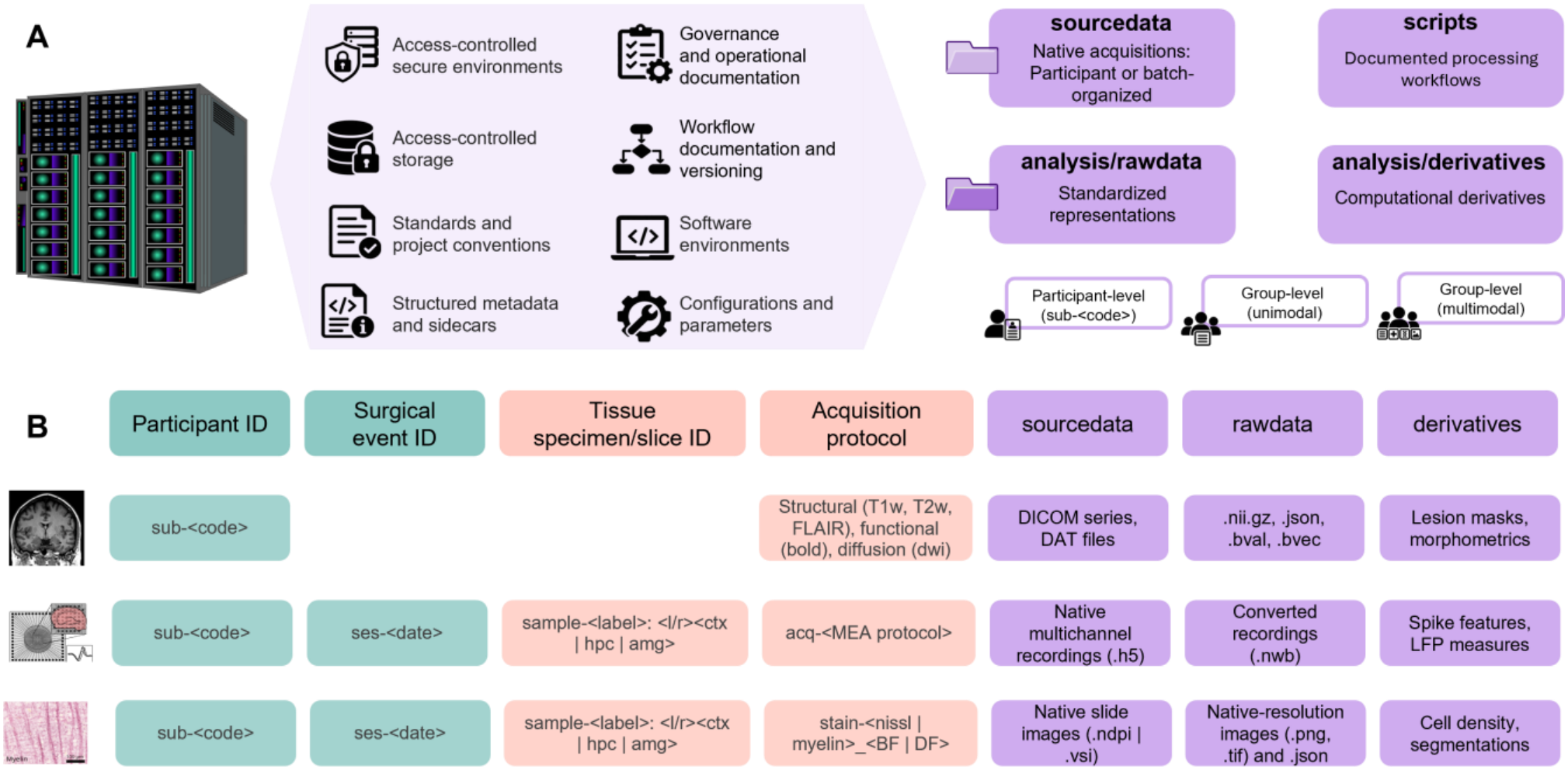
Secure research data architecture and computational provenance. (A) Access-controlled organization of participant- and batch-organized source acquisitions (*sourcedata*), standardized research representations (*rawdata*), computational *derivatives*, and documented processing workflows (*scripts*) within institutional computing environments. Supporting documentation includes the Data Organization Plan (DOP), Data Protection Plan (DPP), standard operating procedures (SOPs), and access rules. (B) Representative provenance relationships linking participants, surgical events, tissue specimens and slices, acquisition protocols, and research data objects across magnetic resonance imaging (MRI), microelectrode array (MEA) electrophysiology, and histology. Naming conventions and file representations follow the Brain Imaging Data Structure (BIDS) where applicable, complemented by project-specific conventions and emerging standards. Batch-organized acquisitions require additional controlled sample-to-batch linkage. Supplementary Table S2 (Online Resource 1) summarizes modality-specific linkage relationships, supporting records, and verification procedures. *Abbreviations*: DICOM, Digital Imaging and Communications in Medicine; NIfTI, Neuroimaging Informatics Technology Initiative; JSON, JavaScript Object Notation; NWB, Neurodata Without Borders; LFP, local field potential; BF, bright-field microscopy; DF, dark-field microscopy; ctx, cortex; hpc, hippocampus; amg, amygdala; l/r, left/right; FLAIR, fluid-attenuated inversion recovery; BOLD, blood oxygenation level-dependent; DWI, diffusion-weighted imaging.

Fig. 2B illustrates provenance through persistent identifiers and structured naming conventions. Original filenames and directories are retained where required for compatibility or provenance, with contextual information recorded in parent directories, lookup tables, or metadata. *In vivo* neuroimaging relies primarily on standardized data organization, acquisition metadata, and processing records. Manual lesion masks remain linked to the selected diagnostic MRI session and reference T1-weighted acquisition, as specified in the public Data Organization Plan (DOP, version 1.1, Online Resource 3). Tissue-derived modalities additionally require specimen and slice identifiers, allocation records, SOPs, and acquisition metadata. The extent of machine-readable linkage, verification, and computational provenance varies across modalities and processing stages. Supplementary Tables S2 and S4 (Online Resource 1) summarize the corresponding linkage procedures and metadata requirements, respectively.

### 2.4 Documentation, workflow coordination, and data governance

Documentation establishes responsibilities, procedures, and verification points across clinical and research activities. Core documents include the operating-room-to-laboratory SOP (Kyyriäinen et al., 2026), internal and public Data Organization Plan (DOP), Data Management Plan (DMP), controlled Data Protection Plan (DPP), acquisition and tissue-allocation records, lookup tables, onboarding materials, and analysis documentation. The public DOP specifies reusable organization, naming, and provenance conventions. The internal DOP and DPP govern operational procedures, data protection, transfer, access, and disclosure. The DPP specifies pseudonymization at acquisition or export, controlled transfer between clinical and research systems, communication and disclosure safeguards, backup procedures, secure computation, and requirements for external processing.

*Governance controls* -design principle P1 -apply at transitions between clinical care, tissue handling, acquisition, and analysis. Direct identifiers remain within authorized clinical environments; research activities use pseudonymized identifiers and purpose-limited information. Consent is verified before relevant research acquisitions or data release. Sensitive linkage information, including exact surgery dates, remains in controlled project records. Clinical decisions, consent, tissue processing, acquisitions, and follow-up occur asynchronously. Automated transfer and consistency checks are therefore supplemented by human verification when clinical or governance information remains unresolved. As an additional precaution, participant identifiers (e.g., *s*ub-ES <CODE>) are not included in publicly shared resources. Although these pseudonymized codes do not directly identify individuals, the surgical subcohort represents a fraction of the larger Kuopio EpiBiomarker study with approximately 3,500 individuals on file. Since these participants are potentially contributing to multiple modality-specific publications, withholding consistent codes could minimize the possibility of linking clinical, pathological, and tissue-derived findings across studies while restricting the essential linkage relationships within controlled project records.

Access to clinical records, research storage, computing resources, and analytical datasets is role- and purpose-specific. External access requires authorization and applicable agreements, while non-sensitive outputs may be shared as permitted. New researchers receive training in project identifiers, sensitive-data handling, naming, provenance, and quality control (QC). Changes to variable definitions and organizational conventions are centrally reviewed and versioned to preserve linkage and interpretation across datasets and derivatives.

### 2.5 Semantic metadata harmonization and data dictionaries

Standardized file organization does not ensure that variables have comparable meanings across datasets. This became apparent when clinical variables from the local REDCap database were compared with metadata from two public focal epilepsy neuroimaging datasets released by the University Hospital Bonn (Schuch et al., 2023) and IDEAS I released by the University College London Hospital (UCLH) (Taylor et al., 2025). We therefore established two complementary metadata layers.

The first layer, *operational project dictionary (OPD)*, supports local data interpretation and management. It records source definitions, originating systems, entity levels, data types, units, permitted values, time points, sensitivity, provenance, and verification status. Selected REDCap fields correspond to concepts in the EpiCARE Registry template (<u>EpiCARE WG12</u>). As this template is distributed to participating centers on request and remains under revision, we reference its field-level coding without reproducing the template in public resources.

The *analysis-oriented harmonization schema (AHS)* maps selected variables to common representations for cross-dataset analysis. It complements the OPD without replacing source values or definitions. Original values and explicit mapping or derivation rules are retained to preserve interpretability and traceability.

We applied the AHS to selected variables from the EpiBiomarker multimodal surgical subcohort, Bonn, and IDEAS I. The 42-variable schema covers participant and cohort descriptors, demographics, epilepsy onset and etiology, MRI characteristics, lesion location and laterality, surgical procedures, postoperative pathological diagnosis (PAD), antiseizure medication burden, and longitudinal seizure outcomes. PAD is distinguished from imaging-defined etiology. Surgical variables separately describe laterality, anatomical targets, procedure class, additional components, and reoperation status to accommodate complex or bilateral cases. Outcomes are represented at 3 months postoperatively and at annual intervals, where available.

Supplementary Note S1 (Online Resource 1) describes the cross-cohort mapping and semantic validation procedures. The machine-readable AHS v1.0 (Online Resource 2) defines the 42 harmonized variables, their permitted representations, and associated harmonization conventions.

### 2.6 Computational provenance and reproducible analysis pipelines

Computational workflows differ across imaging, electrophysiological, microscopy, omics, and multimodal analyses. Most source acquisitions are organized by participant, whereas molecular assays such as sequencing and proteomics may be acquired and processed in multi-sample batches, with sample-level relationships and derivatives maintained through controlled identifiers and lookup records. Rather than imposing a single processing environment, the framework defines common provenance elements, including identifiable inputs, software and algorithm versions, processing dates, configurations, execution logs, and outputs, where available. Implementation varies across modalities: selected pipelines use version-controlled scripts and structured workflows, including Snakemake (Mölder et al., 2025), while others rely on documented software versions, processing parameters, instrument records, and laboratory documentation. More structured workflows support execution monitoring and selective rerunning of incomplete or failed jobs, although historical workflow versions and exact execution environments cannot necessarily be recovered for all modalities.

`Derivatives` are organized by scope as participant-level, `group-unimodal`, or `group-multimodal` outputs. Where applicable, group-level analyses additionally retain the input files, relevant workflow or software versions for preprocessing, environment configurations, run logs, QC and other execution records to support cohort reconstruction and reproducible execution. For example, DICOM series from longitudinal diagnostic and research-protocol MRI are converted to BIDS-organized NIfTI images and metadata using version-controlled Snakemake workflows. Standardized inputs are processed with a suite of analysis pipelines, including but not limited to CAT12/26 for tissue segmentation and cortical morphometry (Gaser et al., 2024), FreeSurfer for surface-based anatomical processing (Fischl, 2012), and HippUnfold for hippocampal subfield segmentation and intrinsic-coordinate morphometry (Dekraker et al., 2022)(DeKraker et al., 2026). Our implementation additionally utilizes Slurm-managed jobs and Apptainer containers, enabling execution monitoring and selective rerunning of incomplete jobs. Representative workflows and their retained provenance are summarized in Table 2.

**Table 2.** Modality-specific computational workflows and retained provenance records in the RDM framework. The table summarizes data transformations, execution environments, provenance information and quality-control, verification, or recovery procedures across imaging, electrophysiology, microscopy, omics, and group-level analyses. Implementation status is distinguished where workflows are not yet operational or evaluated.

| **Data/process** | **Transformation** | **Workflow / environment** | **Provenance retained** | **QC / verification / recovery** |
|---|---|---|---|---|
| **In vivo MRI: DICOM-based standardization** | Clinical diagnostic and research-protocol MRI DICOM series to NIfTI images and JSON metadata; BIDS organization where applicable | dcm2bids; Snakemake workflow | Source series, participant/session, sequence information, conversion configuration, software version, logs, and output paths | Source-to-output completeness checks, metadata review, BIDS validation where applicable |
| **In vivo MRI: MREG, MD-MRI, and associated physiological recordings** | Native MREG acquisitions and MD-MRI data to reconstructed images, time series, or quantitative maps, where implemented; Cardiac and respiratory recordings to interpretable signals or synchronized analysis inputs, where processed | Sequence-specific reconstruction and analysis software; Acquisition-system export and project-specific processing | Scanner-native raw MRI data (e.g., Siemens .dat files for MREG acquisitions), sequence parameters, reconstruction settings, MD-MRI acquisition logs, processing configurations, and output locations; Original physiological signals, sampling information, recording timestamps or triggers, corresponding MRI run identifiers, and processing parameters | Source and companion-file completeness; acquisition-to-output correspondence; reconstruction and image QC; Signal completeness and MRI-run association; synchronization verification where documented |
| **In vivo MRI: cortical and tissue morphometry** | 3D T1w to tissue segmentation, cortical surface reconstruction, surface-based morphometry | FreeSurfer (Fischl, 2012) and CAT12/26 (Gaser et al., 2024); Documented environment and version provenance | Input participant/session; pipeline and software version; parameters; derivative locations | pipeline-specific automated and visual QC |
| **In vivo MRI: Hippocampal morphometry** | 3D T1w to hippocampal subfield segmentation, unfolded surfaces, and morphometric derivatives | HippUnfold (Dekraker et al., 2022) (DeKraker et al., 2026) with Slurm-managed execution and apptainers | Input participant/session; workflow/software version; logs; derivatives | automated and visual QC; selective rerun of failed/incomplete jobs |
| **Metadata harmonization** | source clinical/cohort fields to harmonized analysis variables | Documented Python workflow | Source values; AHS version (Online Resource 2); mapping rules; generated variables | Rule-based consistency checks; clinical review |
| **Ex vivo MRI** | Bruker-native tissue imaging to reconstructed structural images, diffusion/relaxation measurements, and quantitative parameter maps where available | 9.4 or 11.7-T MRI acquisition and reconstruction; local quantitative MRI processing | Parent specimen, tissue orientation, native source files, acquisition parameters, reconstruction settings, and derivative locations | Source completeness, specimen identity and orientation, image QC, and review of source-to-derivative correspondence |
| **Histology/brightfield microscopy** | Tissue sectioning and staining to digitized slides; image processing and quantitative morphology such as cell density or area | Olympus/Leica slide-scanning systems; image processing and analysis tools | Specimen and section identifiers, staining protocol, slide/image identifiers, scanner settings, image resolution, and processing records | Section identity and orientation, stain/image integrity, visual QC, and consistency of section-to-slide relationships |
| **Electron microscopy** | Serial block-face SEM image acquisition to 3D image stacks, preprocessing, and segmentation or quantitative analysis of cellular ultrastructure | FEI Quanta/3View acquisition; Microscopy Image Browser and project-specific analysis scripts | Specimen/block identifiers, acquisition settings, voxel dimensions, source image stacks, preprocessing parameters, and output locations | Image-stack completeness, acquisition artifacts, spatial consistency, and segmentation review where applicable |
| **Microelectrode Array recordings** | Multichannel extracellular recordings for threshold-based extracellular action-potential detection, LFP analysis and other electrophysiological measurements | MEA2100-Mini/MCS and Hippo-MEA where applicable; NeuroExplorer and modality-specific analysis scripts | Specimen/slice identifiers, electrode/channel maps, sampling, recording protocol, acquisition filenames, analysis parameters, and output locations | Recording completeness, channel/electrode integrity, noise and signal review, and traceability to source recordings |
| **Patch clamp** | Acquired current/voltage recordings to electrophysiological measurements; cell morphology reconstruction where performed | Axopatch 200B, Digidata 1440A, Clampex, and Neurolucida where applicable; other analysis tools where documented | Parent slice, recorded cell/reference, acquisition settings, protocols, original recordings, software parameters, and derived measurements | Recording-file completeness, protocol consistency, cell/recording identifiers, and acquisition-specific QC |
| **Proteomics** | LC-MS/MS data to peptide/protein identification and quantification; activity-based protein profiling where applicable | Mass spectrometry acquisition and processing software (platform and versions not summarized) | Sample and batch identifiers, instrument-source files, acquisition parameters, processing workflow, reference database, and output tables | Sample-to-batch reconciliation, source-to-result correspondence, and assay-specific QC where documented |
| **Single-nucleus RNA sequencing (snRNA-seq)** | Provider-delivered FASTQ reads to per-library gene-by-nucleus count matrices, batch-level combined matrices, and downstream analyses | nf-core/scrnaseq, with Cell Ranger or simpleaf/alevin-fry processing as applicable; Slurm | Library and batch identifiers, sample sheets, FASTQ checksums and provider reports, reference genome and annotation versions, software versions, run parameters, logs, and output paths | Sample/library reconciliation; reads and genes per nucleus; nucleus-level QC filtering; source-to-matrix correspondence |
| **Spatial transcriptomics** | On-instrument transcript decoding and cell segmentation to transcript locations and cell-by-gene matrices | 10x Genomics Xenium Analyzer and onboard analysis; downstream analysis scripts | Slide and run identifiers; gene panel; instrument software version; analysis summary; output bundle; and derivative paths | Instrument QC summary (e.g., transcripts per cell, decoding quality); standard cell-level QC filtering |
| **Group-level unimodal analysis** | Participant-level, single-modality derivatives and clinical variables to cohort-level statistical/modeling outputs | Documented analysis workflow | input participant manifest; contributing derivative/pipeline versions; configuration; code version; outputs | completeness checks; analysis-specific QC |
| **Group-level multimodal analysis** | At least two research modality derivatives from imaging, electrophysiology, microscopy, and omics into integrated analyses | Documented multimodal workflow | input datasets and modality manifests; preprocessing versions; feature definitions; configuration; outputs | cross-modal linkage checks; analysis-specific QC |

***Note.*** Implementation and verification vary by modality. Platform-specific examples are reported where documented; additional processing environments and run-level metadata are not summarized here. Technical QC is distinguished from acquisition and deposition status. AHS, analysis-oriented harmonization schema; BIDS, Brain Imaging Data Structure; CAT, Computational Anatomy Toolbox; DICOM, Digital Imaging and Communications in Medicine; FASTQ, sequencing-read file format containing sequence and quality information; IHC, immunohistochemistry; JSON, JavaScript Object Notation; LC-MS/MS, liquid chromatography–tandem mass spectrometry; LFP, local field potential; MCS, Multi-Channel Systems; MD-MRI, multidimensional diffusion-relaxation magnetic resonance imaging; MEA, microelectrode array; MIB, Microscopy Image Browser; MREG, magnetic resonance encephalography; MRI, magnetic resonance imaging; NIfTI, Neuroimaging Informatics Technology Initiative; QC, quality control; SBF-SEM, serial block-face scanning electron microscopy; snRNA-seq, single-nucleus RNA sequencing; T1w, T1-weighted.

### 2.7 RDM implementation and validation

We evaluated framework implementation across five complementary domains: *linkage integrity, metadata and semantic integrity, structural and technical validity, computational provenance,* and *governance implementation* (Table 3). These domains assess parent-child traceability, metadata completeness and consistency, conformity to technical specifications, reproducibility of computational outputs, and application of governance controls.

**Table 3.** RDM implementation and validation criteria across five assessment domains. For linkage integrity, *n/N* denotes verified relationships relative to applicable relationships assessed, rather than the number of participants. Modality coverage is reported separately in Supplementary Table S3.

| **Assessment domain** | **Operational question** | **Method and records** | **Outcome reported** |
|---|---|---|---|
| **Linkage integrity** | Can each object be traced to its expected parent? | Identifier and lookup tables; modality records; SOP records | n/N relationships resolved or unresolved or ambiguous relationships |
| **Metadata and semantic integrity** | Are the required metadata present, and are mappings reproducible while preserving source information? | Completeness checks; source-to-harmonized comparison; expert review | missingness; mapping exceptions; reviewed variables |
| **Structural and technical validity** | Does the standardized representation satisfy its documented specification and required quality check? | Applicable validator; conversion checks; modality-specific quality check | errors/warnings; corrective action; quality check status |
| **Computational provenance** | Can a derivative be traced to its inputs and execution context? | Workflow/log/configuration audit; representative rerun where feasible | Complete/partial provenance record; missing provenance elements; rerun status where assessed |
| **Governance implementation** | Are required governance controls documented and applied? | review of consent gates, access roles, SOP/DOP/DPP, and verification points | Documented control points, exceptions or unresolved cases where applicable |

**Table 4.** Implemented RDM controls and representative records. JSON: JavaScript Object Notation; NIfTI: Neuroimaging Informatics Technology Initiative; QC: Quality check; RDM: Research data management. Supplementary Table S2 describes modality-specific linkage and verification procedures.

| **Object/workflow** | **Implemented RDM controls** | **Evidence and records** |
|---|---|---|
| **Participant/ Preoperative** | Pseudonymization, consent verification, approved clinical-to-research transfer for diagnostic MRI, research-protocol preoperative MRI acquisition | Pseudonymous participant identifier (sub-<label>, with sub-ES for patients and sub-EK for volunteers; separate project-controlled identifier namespaces for patients and healthy volunteers; consent status; minimized clinical metadata; source-system reference; linkage to diagnostic/research imaging and surgical planning where applicable. |
| **Surgical event/ Intraoperative** | First surgery or re-surgery represented separately; surgery-specimen and neuronavigation linkage | Procedure; side/lobe; neuronavigation localization; reference image; coordinate system; clip/location identifiers; timestamps for intraoperative and postoperative events including resection, dissection, transport, oxygenation; anatomical orientation; neuronavigation markers; surgical/specimen identifiers; tissue transfer to clinical pathology and research laboratories. |
| **Tissue specimen, slice allocation / postoperative** | Anatomical specimen identity and section-level provenance maintained through dissection and allocation | Participant-linked anatomical specimen identifier; photographs/3D documentation where available; lookup records retaining reference orientation, slice order, position interval, thickness, and allocated modality; e.g., sub-ES<label>_lctx or sub-ES<label>_rhc for left cortex or right hippocampal resection; sub-ES<label>*_lctx_*ses-D01*_MEA-{protocol}_p1800-p2100* |
| **Source acquisitions and records** | Acquisition linked to participant/specimen/slice while preserving instrument-source representation where required | modality acquisition record; parent specimen/slice; source filenames and metadata in sourcedata; acquisition protocol as explained in (Kyyriäinen et al., 2026) (Pelkonen et al., 2026)and instrument metadata |
| **Standard rawdata** | BIDS-organized representations in rawdata with metadata; standardized/project-specific representations remain linked to identifiable source inputs and conversion records. | BIDS-organized MRI with NIfTI and JSON files in rawdata. Representative directory structures and naming conventions are provided in the public DOP (Online Resource 3). |
| **derivatives** | Participant-level and group-level derivatives linked to identifiable source or standardized inputs; retained processing records include workflow/software version, configuration, logs, QC information, and analysis-run provenance. | e.g., analysis/derivatives/sub-<label>/ses-invivoMRI/anat/... or analysis/derivatives/group-unimodal/hippunfold2_out/sub-<label> |
| **Scripts for analysis run** | Standardized representations and analytical derivatives remain linked to identifiable inputs and processing context. | input dataset; code/workflow version; environment; configuration; logs; outputs |

Modality coverage was assessed separately from the five validation domains and is reported in Supplementary Table S3 (Online Resource 1). For participant-organized data, coverage was determined from nonempty source-data folders or records in the project repository; batch-organized molecular assays were assessed using laboratory acquisition inventories and associated records. Coverage was expressed as the number of unique participants with modality-specific evidence (n/N; N=number of patients in the EpiBiomarker multimodal surgical subcohort), independently of linkage verification, technical QC, and analysis eligibility.

We assessed metadata and semantic integrity against OPD definitions and the AHS mapping rules described in section 2.5 and Supplementary Note S1. *Data coverage* was assessed independently of technical QC, downstream analysis eligibility, and presence or absence of an expected cellular, electrophysiological, imaging, or molecular outcome. Tissue allocated to a modality without completed acquisition was recorded separately from an acquired dataset, and an acquisition was counted when the corresponding data collection had been performed and an acquisition record or source dataset could be identified. A Python notebook extracts tissue-to-modality allocations from sample notes, standardizes project-specific modality labels, and flags ambiguous records for review. We used ChatGPT (OpenAI) to assist with code development for the public version of the notebook, which includes synthetic examples. No participant-level records or original sample notes were provided to ChatGPT. A documented allocation alone does not establish that an acquisition was completed, that data were deposited, or that a specimen was linked to the correct digital record.

*Validation* was performed at the level supported by each modality rather than assuming uniform machine-readable implementation across the project. Automated checks were complemented by expert review where clinical interpretation, tissue provenance, semantic mapping, or technical quality could not be established reliably from automated criteria alone. The assessment characterizes framework implementation and traceability and does not constitute an independent legal, information-security, usability, or infrastructure-performance audit.

## 3 Results

### 3.1 RDM framework deployment

As of 1 May 2026, the EpiBiomarker multimodal surgical subcohort comprised 35 patients with drug-resistant focal epilepsy who had undergone resective epilepsy surgery at Kuopio University Hospital (16 females, 19 males; 31.94 ± 15.62 years at surgery, 19.27 ± 13.41 years at onset, 21.06 ± 14.54 years at epilepsy diagnosis, and 27.73 ± 16.71 years at etiological diagnosis). The cohort included temporal and extratemporal procedures, lesion-directed operations, and reoperations, requiring the framework to accommodate heterogeneous surgical events and specimen availability.

Research tissue was available from 25/35 patient-surgery pairs, reflecting variation in surgical procedure, anatomical resection, clinical diagnostic requirements, and specimen allocation. Collected tissue for research use included resected cortical specimen (19/25), hippocampal specimen (15/25), amygdala specimen (15/25), and tumor lesions (9/25). Among 26 adult patients with positive consent for research-protocol preoperative MRI, data was acquired from 24 patients (11 females, 13 males; 35.08 ± 10.84 years at MRI acquisition) one day before the surgery. A similar protocol was followed for research-protocol MRI acquisition from 33 separately recruited reference participants as healthy volunteers with no history of adult or pediatric seizures (15 females, 18 males; 40.18 ± 10.56 years). Across the deployed workflow, the framework integrates clinical and surgical metadata, longitudinal diagnostic imaging from hospital PACS records, neuroradiologist-annotated lesion masks, intraoperative neuronavigation-derived localization as 3D coordinates of markers exported from proprietary software environments (Medtronic StealthStation™ S8 navigation platform or BrainLab), tissue allocation records, tissue-derived experimental data, and postoperative pathology and treatment outcomes in Engel scores. Postoperative pathological diagnoses were extracted from the REDCap-hosted clinical database and may differ from the preoperative imaging-based etiological assessment. Table 4 provides representative implemented controls and records.

Modality coverage varied with tissue availability, specimen allocation, and modality-specific feasibility. Supplementary Table S3 (Online Resource 1) summarizes acquisition and source-data evidence for the 35 surgical participants. Diagnostic MRI data were available for all 35 participants, comprising 160 sessions, including 123 before surgery, three on the surgery date, and 34 after surgery. Research-protocol preoperative MRI was available for 24/35 participants (68.6%), of whom 17/24 (70.8%) had all five expected standardized modality folders (`anat, fmap, func, dwi,` and `mreg`). Tissue-derived modality coverage ranged from 5/35 participants (14.3%) for calcium imaging and proteomics to 18/35 (51.4%) for electron microscopy, ex vivo MRI, and MEA. These counts describe documented acquisition or source-data availability independently of linkage verification, technical QC, and downstream analysis eligibility.

### 3.2 Validation and provenance outcomes

The deployed records supported the linkage model across clinical, surgical, specimen, and acquisition levels, although the depth of machine-readable and independently verified relationships varied by modality. For MRI, converted datasets were assessed for required metadata and applicable BIDS validation. Source-to-standardized audits identified incomplete or inconsistent representations requiring review, including tissue-level discrepancies in ex vivo MRI directories that were not apparent from laterality alone. For acquisition systems requiring preserved native organization, linkage was maintained without renaming source files. For batch-organized molecular assays, source and derivative data were maintained separately, with tissue provenance dependent on controlled sample, library, section, and batch-level lookup records.

Selected processing workflows, including in vivo MRI, T1w-based morphometrics, ex vivo MRI, histology, and MEA, retained identifiable input datasets, software and environment versions, processing configurations, execution records, and corresponding outputs. These records supported retrospective inspection and selective rerunning of incomplete or failed processing jobs. Other modality-specific workflows relied on documented software or algorithm versions, processing dates, instrument records, and laboratory documentation. Historical workflow states and exact execution environments were not uniformly recoverable across modalities.

Semantic harmonization produced AHS version 1.0 with 42 analysis-oriented variables spanning demographic, clinical, surgical, outcome, and MRI acquisition domains. Source values and explicit mapping decisions were retained where direct equivalence could not be established; imaging-defined etiology remained distinct from postoperative histopathology, surgical information was decomposed into reusable components, and postoperative outcomes retained their source classification scale.

No unresolved consent-gating exceptions were identified among the 35 surgical participants included in the repository audit. Technical QC and analysis eligibility were recorded independently of acquisition and repository presence. This step in part relied on human verification to confirm that consent status, surgical, pathology, acquisition, or longitudinal outcome information released at different time points were transferred to secure research storage.

## 4. Discussion

### 4.1 End-to-end linkage as the principal contribution

This study demonstrates the feasibility of an operational RDM framework supporting end-to-end linkage and provenance across clinical care, surgical tissue handling, experimental acquisition, and computational analysis within existing hospital, laboratory, and computing environments. Deployment across the surgical cohort connected participant and surgical records with tissue specimens, slice allocations, modality-specific acquisitions, source data, standardized datasets, analytical derivatives, and analysis runs. Participants contributed different combinations of modalities depending on consent, surgery, tissue availability, specimen allocation, and experimental feasibility. Acquisition systems also differed in their native file formats, directory structures, and recording configurations, including those used for MEA and Hippo-MEA. The framework accommodated this heterogeneity by representing data coverage, linkage verification, technical QC, and downstream analytical eligibility separately.

The principal contribution is an architecture connecting governance, linkage, and provenance across established clinical and research systems. In tissue-based human neuroscience, compliance with a modality-specific data standard alone cannot establish the relationship between a measurement and its originating surgical event, anatomical specimen, physical subdivision, or analytical derivative. A BIDS-organized imaging dataset, for example, may require additional records to establish these relationships. By documenting clinical, anatomical, and computational provenance explicitly, the framework provides a foundation for cross-modal integration, semantic harmonization, and reproducible analysis.

One immediate downstream use of this provenance is cross-scale spatial registration. The companion SOP explicitly identifies co-registration of resected tissue with *ex vivo* and preoperative MRI and preserves the required spatial information through neuronavigation coordinates, specimen orientation, and a defined tissue reference surface (Kyyriäinen et al., 2026). Previous work in temporal lobe epilepsy enabled subfield-specific associations between preoperative MRI measures and quantitative histopathology (Goubran et al., 2016), while recent work has investigated the prediction of hippocampal microstructure using multidimensional *ex vivo* MRI (Narvaez et al., 2026). The present RDM framework supports such analyses by preserving the spatial, anatomical, and procedural provenance required for their implementation and reproducibility.

### 4.2 Implemented RDM framework in clinical and neuroscience research

As summarized in Table 1, the implemented framework complements existing clinical RDM systems and neuroscience data infrastructures. Clinical RDM approaches have emphasized structured longitudinal information, governance, usability, and multimodal integration within institutional environments (Schweinar et al., 2024) (Ohta et al., 2024). Neuroscience infrastructures and standards such as Pennsieve and BIDS support multimodal curation, standardized organization, collaborative analysis, and FAIR reuse (Goldblum et al., 2025) (Gorgolewski et al., 2016). These developments are essential, but standardized organization alone does not guarantee semantic interpretability or end-to-end provenance. A 2026 *Neuroinformatics* audit of OpenNeuro, for example, found widespread use of BIDS event files but substantially less complete software-interpretable semantic metadata (Xu, 2026). The present framework therefore treats standards as one layer of RDM alongside source preservation, explicit linkage, semantic mapping, and computational provenance.

Within the epilepsy research ecosystem, initiatives including EPITARGET, EpiBioS4Rx, and ILAE Big Data commission have demonstrated the value of common data elements (CDE), harmonized acquisition, and infrastructure for integrating heterogeneous data -motivated in part by reproducibility and translational limitations (Lapinlampi et al., 2017) (Duncan et al., 2019) (Lhatoo et al., 2020)(Josephson et al., 2024). INTUITION provides a closely related epilepsy-specific implementation, integrating electronic health records, co-registered EEG and neuroimaging, spatially localized surgical tissue, histology, and omics within a dedicated informatics platform (Maharathi et al., 2023). Its tissue inventories, co-registration tools, data reviewers, and cohort selection demonstrate the value of multimodal integration for clinical and translation research. The Human Intracerebral EEG Platform (HIP) further illustrates the importance of governed, collaborative computing environments for sharing and analyzing sensitive epilepsy neuroimaging and electrophysiological data across institutions (Ciumas et al., 2026).

Challenges identified by (Maharathi et al., 2023), including heterogeneous multisite data, labor-intensive manual processing, and source datasets distributed across siloed systems, are also relevant to our implementation. Our framework complements these initiatives by preserving governance, specimen-to-slice provenance, source-data organization, semantic mappings, and computational traceability across existing hospital systems, modality-specific laboratory workflows, and institutional computing environments without requiring consolidation into a single platform. Our evaluation further distinguishes documented data availability from linkage verification, technical validity, and downstream analytical eligibility. Together, these approaches provide complementary strategies for connecting epilepsy care with multimodal research, extending from surgical events and resected tissue to reproducible computational analyses.

### 4.3 Lessons from a multimodal RDM implementation

RDM implementation across heterogeneous imaging, electrophysiological, microscopy, histological, molecular, and clinical workflows highlighted the importance of preserving context across acquisition and processing stages. Where instrument-native filenames, formats, and directory structures are required for interpretation or software compatibility, premature restructuring can compromise reproducibility. Most source acquisitions were therefore retained in participant-organized directories under sub-ES<code> while batch-based omics acquisitions were maintained in controlled modality-specific storage. Standardized datasets and computational derivatives were linked to their originating acquisitions through metadata and controlled lookup records. This approach is consistent with practical bioimaging RDM guidance emphasizing proprietary formats, technical metadata, data transfer, conversion, and routine laboratory practices as components of FAIR implementation (Schmidt et al., 2024). Automated checks were complemented by human verification where clinical meaning, governance status, or exceptional cases could not be resolved reliably through machine-readable rules. An additional consideration is that technical and biological interpretability requires modality-specific metadata beyond source-file organization. For example, Wang et al. proposed common data elements for preclinical high-frequency oscillation research covering recording parameters, event definitions and detection, reporting, and biological or disease context (Wang et al., 2026). Their distinction between core and optional elements illustrates how standardized metadata requirements can accommodate heterogeneous experimental protocols without imposing uniform acquisition procedures. In the present RDM framework, modality-specific specifications complement the cross-modal provenance model: recording conditions maintained in source data and analytical decisions describe how measurements were generated and interpreted, whereas specimen, surgical, and acquisition relationships establish their clinical and anatomical origin. Preserving both levels of information is necessary for meaningful comparison and reproducible downstream analyses.

A second lesson was that semantic interoperability required separating operational from analytical meaning. The OPD introduced here preserves definitions, source systems, timing, sensitivity, provenance, and verification of information needed to interpret the clinical-research workflow. The AHS instead defines a selected set of common variables for reproducible cross-dataset analysis. Harmonization of the EpiBiomarker multimodal surgical subcohort with the public Bonn (Schuch et al., 2023) and IDEAS I (Taylor et al., 2025) epilepsy-MRI datasets showed that related variables can differ in terminology, granularity, coding, timing, and follow-up. Harmonization therefore preserves source values and explicit mapping decisions in the corresponding cohort-specific records. The AHS distinguishes imaging-defined etiology from postoperative histopathology, decomposes surgical information into reusable components, and preserves the original outcome classification scales. This distinction is also consistent with recent ILAE terminology, in which etiology and electroclinical syndrome are complementary rather than interchangeable (Specchio et al., 2026) and with evidence that hippocampal sclerosis may arise through multiple interacting etiological pathways (Deleu et al., 2025).

Together, these findings support a practical implementation of FAIR stewardship in multimodal clinical neuroscience. The public DOP, machine-readable AHS, and reusable computational notebook provide shareable specifications and tools derived from an operational research environment. Protected participant-level records and sensitive linkage information remain within controlled institutional systems. Reproducible computation additionally depends on identifiable inputs, documented software environments, processing configurations, and retained analysis-run provenance (Zhao et al., 2024). These complementary provisions support methodological reuse while respecting the confidentiality and governance requirements of deeply characterized clinical cohorts.

### 4.4 Limitations and future directions

A few limitations follow directly from the implementation and inspire future developments. First, implementation maturity remains modality dependent. MRI and established computational workflows support comparatively structured, machine-readable provenance, whereas some tissue-derived workflows still rely partly on lookup records, SOP documentation, and expert verification. Historical processing environments and execution records are also unevenly recoverable. Second, the framework was implemented within one clinical-research ecosystem. Its transferability to independent institutional environments remains to be evaluated. Similarly, the AHS demonstrates analysis-oriented harmonization across selected epilepsy cohorts, and its coverage can be extended to additional clinical concepts and modalities. Third, our assessment characterized framework deployment, traceability, and documented validation procedures. It did not establish quantitative improvements in research efficiency or constitute an independent legal, information-security, usability, or infrastructure-performance audit.

Further development will extend the depth and breadth of the current RDM framework. We are currently developing the integration of clinical EEG and *ex vivo* electrophysiology using a similar pipeline of image-guided spatial orientation, harmonization, provenance, and linkage to enable translational research. Ongoing collaboration between clinical experts and researchers across national networks provides opportunities to advance clinical and semantic interoperability. Further RDM development will prioritize machine-readable specimen-to-acquisition linkage, automated completeness and integrity checks, versioned semantic mappings, and evaluation of reusable metadata and provenance across independent datasets and institutional environments.

## Statements and Declarations

### Information Sharing Statement

The <u>EpiBiomarker-Brain RDM framework</u> is available through a public GitHub repository. The versioned release accompanying this article includes the public Data Organization Plan (DOP v1.1), analysis-oriented harmonization schema (AHS v1.0), sample-notes extraction notebook, synthetic examples, and aggregate modality coverage data. The Supplementary Information provides implementation specifications and methodological details (Online Resource 1), the machine-readable AHS (Online Resource 2), and the public DOP (Online Resource 3). Participant-level records, protected linkage information, the operational project dictionary, internal governance documents, and infrastructure-specific security configurations remain restricted.

## Supporting information

Online Resource 1

Online Resource 2

Online Resource 3

## Acknowledgements

We warmly thank the patients, their legal guardians, healthy volunteers, and the Kuopio Epilepsy Center Epilepsy Surgery Group. We also sincerely acknowledge the help of researchers and laboratory technicians Ylli Torn, Hanna Härkönen, Pirjo Hakkarainen, Maarit Pulkkinen, Mirka Tikkanen, and Pasi Miettinen for transfer of resected tissue specimens and histology/IHC processes. Secure data storage and computations were carried out on servers of UEF IT Services and UEF Bioinformatics Center, Biocenter Kuopio, Biocenter Finland, University of Eastern Finland. The electrophysiological acquisitions were made possible by the In vitro and Ex vivo electrophysiology core facility, University of Eastern Finland, Biocenter Kuopio, and Biocenter Finland. This implementation informed the 2026 European Epilepsy Congress session *From Micro to Macro: Multi-center knowledge integration for multimodal insights in epilepsy diagnosis and care*, which brought together complementary perspectives on responsible data sharing, multimodal evidence integration, context preservation, and patient-specific modeling.

## Ethics Approval and Consent to Participate

The Ethics Committee of Kuopio University Hospital approved the patient study (128/2015, April 21, 2015) and the healthy-volunteer study (134/2023, May 23, 2023). The Finnish Medicines Agency (FIMEA) approved the research MRI protocols for patients (FIMEA/2022/006104) and healthy volunteers (FIMEA/2023/004206). Participants or their legal guardians provided written informed consent, as applicable (section 2.1).

## Consent for Publication

No directly identifiable participant information is included in this report. Actual participant-level identifiers and linkage keys are excluded from the public resources.

## Data Availability Statement

The data that support the findings of this study are not openly available due to their sensitive nature. Pseudonymized data may be available from University of Eastern Finland and Kuopio University Hospital, Wellbeing Services County of North Savo to qualified academic investigators following the signing of a material transfer agreement. Data will be shared solely for the purpose of replicating procedures and results reported in this study.

Aggregate results supporting the implementation and evaluation of the RDM framework are reported in the article and Supplementary Information. The modality-specific participant counts, denominators, coverage percentages, and evidence sources reported in Supplementary Table S3 are additionally available in machine-readable CSV format through the accompanying GitHub release.

Participant-level clinical and multimodal research data from the EpiBiomarker multimodal surgical subcohort and associated healthy volunteers are maintained in access-controlled institutional research environments. Public release is restricted by participant confidentiality, consent provisions, and institutional agreements. Integrating clinical, surgical, imaging, and tissue-derived information across publications may increase the risk of participant reidentification.

Public datasets used for cross-cohort harmonization are available from <u>OpenNeuro, dataset ds004199</u> for the Bonn focal cortical dysplasia cohort (Schuch et al., 2023) and the <u>CNNP laboratory’s IDEAS</u> for the Imaging Database for Epilepsy And Surgery (IDEAS I) (Taylor et al., 2025).

## Code Availability

The public sample-notes extraction and tissue-allocation audit notebook, including modality normalization rules, synthetic examples, and environment setup instructions, is continuously released through GitHub at https://github.com/Epibiomarker-Brain/rdm-framework. Code and documentation are subject to the licenses identified in the repository. Additional generic workflows and configurations may be shared where authorized. Infrastructure-specific configurations, credentials, and protected participant-level information are excluded.

## Use of artificial intelligence tools

ChatGPT (OpenAI) was used to assist with language refinement, text organization, consistency checks, and code refinement for the public sample-notes extraction notebook, as described in section 2.7. The authors retain responsibility for the verification of code, analyses, scientific accuracy, interpretations, references, and final manuscript content, and take full accountability for the submitted work.

## Author contributions

Conceptualization: Mastaneh Torkamani-Azar, Tarja Malm, Alejandra Sierra, Olli Gröhn, Reetta Kälviäinen, and Jussi Tohka.

Data curation: Mastaneh Torkamani-Azar, Henri Eronen, Jenni Kyyriäinen, Ekaterina Paasonen, Anssi Pelkonen, Mireia Gomez-Budia, Adriana Della Pietra, Omar Narvaez, Vera Lezhneva, Polina Abushik, Nataliia Novosolova, Liudmila Saveleva, Fateme Ghasemi, Luca Giudice, Yawu Liu, and Antti Huotarinen.

Formal analysis: Mastaneh Torkamani-Azar and Henri Eronen.

Funding acquisition: Ville Leinonen, Tarja Malm, Alejandra Sierra, Olli Gröhn, Reetta Kälviäinen, and Jussi Tohka.

Investigation: Mastaneh Torkamani-Azar, Henri Eronen, Jenni Kyyriäinen, Ekaterina Paasonen, Anssi Pelkonen, Mireia Gomez-Budia, Adriana Della Pietra, Omar Narvaez, Liudmila Saveleva, Fateme Ghasemi, Luca Giudice, Leena Jutila, Tuomas Rauramaa, Arto Immonen, Henna-Kaisa Jyrkkänen, Ville Leinonen, Tarja Malm, Alejandra Sierra, Reetta Kälviäinen, KEC Epilepsy Surgery Group, and Jussi Tohka.

Methodology: Mastaneh Torkamani-Azar, Henri Eronen, and Jussi Tohka.

Project administration: Juhana Hakumäki, Tuomas Rauramaa, Tarja Malm, Alejandra Sierra, Olli Gröhn, Reetta Kälviäinen, and Jussi Tohka.

Resources: Juhana Hakumäki, Antti Huotarinen, Leena Jutila, Tuomas Rauramaa, Arto Immonen, Henna-Kaisa Jyrkkänen, Ville Leinonen, Tarja Malm, Alejandra Sierra, Olli Gröhn, Reetta Kälviäinen, KEC Epilepsy Surgery Group, and Jussi Tohka.

Software: Mastaneh Torkamani-Azar and Ekaterina Paasonen.

Visualization: Mastaneh Torkamani-Azar, Jenni Kyyriäinen, and Mireia Gomez-Budia. Writing – original draft: Mastaneh Torkamani-Azar and Jussi Tohka.

Writing – review & editing: Mastaneh Torkamani-Azar, Ekaterina Paasonen, Mireia Gomez-Budia, Ville Leinonen, Tarja Malm, Alejandra Sierra, Reetta Kälviäinen, and Jussi Tohka.

All authors critically reviewed the manuscript and approved the final version for submission.

## Supplementary Materials

### Online Resource 1

ESM_1.pdf includes Supplementary Tables S1-S4 and Supplementary Note S1 covering operational terminology, physical-to-digital linkage, modality coverage, metadata requirements, and cross-cohort semantic harmonization.

### Online Resource 2

ESM_2.zip contains ESM_AHS_v1.0.json with the Analysis-oriented harmonization schema (AHS), version 1.0, provided in machine-readable JSON format, defining 42 variables and associated conventions for cross-cohort epilepsy phenotyping and MRI analyses, and an accompanying ESM_2_README.txt.

### Online Resource 3

ESM_3.pdf contains Public Data Organization Plan (DOP), version 1.1, describing the multimodal data architecture, naming conventions, metadata requirements, and provenance specifications implemented within the EpiBiomarker-Brain research program.

## References

Andreu-Perez, J., Poon, C. C. Y., Merrifield, R. D., Wong, S. T. C., & Yang, G. Z. (2015). Big Data for Health. IEEE Journal of Biomedical and Health Informatics, 19(4), 1193–1208. 10.1109/JBHI.2015.2450362

Azarfar, G., Naimimohasses, S., Rambhatla, S., Komorowski, M., Ferro, D., Lewis, P. R., Gates, D., Shara, N., Gascon, G. M., Chang, A., Mamdani, M., & Bhat, M. (2025). Responsible adoption of multimodal artificial intelligence in health care: promises and challenges. The Lancet Digital Health, 7(12), 100917. 10.1016/J.LANDIG.2025.100917

Ciumas, C., Perrin, F., Sipp, F., Casati, N., Spuhler, G., Boyer, A., Haab, J., Schmid, V. B., Schaffhauser, B., Melissargos, G., Hancock, E., David, O., & Ryvlin, P. (2026). The Human Intracerebral EEG Platform: A Cloud-Based Trusted Research Environment for Collaborative SEEG Research in Epilepsy and Neuroscience. European Journal of Neurology, 33(8), e70702. 10.1111/ENE.70702

Curcin, V., Miles, S., Danger, R., Chen, Y., Bache, R., & Taweel, A. (2014). Implementing interoperable provenance in biomedical research. Future Generation Computer Systems, 34, 1–16. 10.1016/J.FUTURE.2013.12.001

DeKraker, J., Bansal, D., Snyder, M., Karat, B., Talaei, N., Salman, M., Ngo, A., Chen, J., Sahlas, E., Royer, J., Cabalo, D., Glasser, M., Coalson, T., Harwell, J., Torkamani-Azar, M., Liu, Y., Tohka, J., Lau, J., Evans, A., … Khan, A. (2026). A surface-intrinsic framework for topology-preserving hippocampal alignment and precision morphometry. bioRxiv, 2026.07.22.740127. 10.64898/2026.07.22.740127

Dekraker, J., Haast, R. A. M., Yousif, M. D., Karat, B., Lau, J. C., Köhler, S., & Khan, A. R. (2022). Automated hippocampal unfolding for morphometry and subfield segmentation with HippUnfold. eLife, 11. 10.7554/ELIFE.77945

Deleu, B., Jeuris, J., & Van Paesschen, W. (2025). The interacting etiologies of hippocampal sclerosis in epilepsy: A scoping review. Epilepsia. 10.1111/epi.18676

Duncan, D., Vespa, P., Pitkänen, A., Braimah, A., Lapinlampi, N., & Toga, A. W. (2019). Big data sharing and analysis to advance research in post-traumatic epilepsy. Neurobiology of Disease, 123, 127–136. 10.1016/J.NBD.2018.05.026

Eisinger-Mathason, T. S. K., Leshin, J., Lahoti, V., Fridsma, D. B., Mucaj, V., & Kho, A. N. (2025). Data linkage multiplies research insights across diverse healthcare sectors. Communications Medicine 2025 5:1, *5*(1), 58-. 10.1038/s43856-025-00769-y

Fischl, B. (2012). FreeSurfer. *NeuroImage*, 62(2), 774–781. 10.1016/J.NEUROIMAGE.2012.01.021

Gaser, C., Dahnke, R., Thompson, P. M., Kurth, F., Luders, E., & the Alzheimer’s Disease Neuroimaging Initiative, the A. D. N. I. (2024). CAT: a computational anatomy toolbox for the analysis of structural MRI data. GigaScience, 13, 1–13. 10.1093/GIGASCIENCE/GIAE049

Gehrmann, J., Herczog, E., Decker, S., & Beyan, O. (2023). What prevents us from reusing medical real-world data in research. Scientific Data, 10(1), 459. 10.1038/S41597-023-02361-2

Goldblum, Z., Xu, Z., Shi, H., Orzechowski, P., Spence, J., Davis, K. A., Litt, B., Sinha, N., & Wagenaar, J. (2025). Pennsieve: A Collaborative Platform for Translational Neuroscience and Beyond. Scientific Data 2025 12:1, 12(1), 1834-. 10.1038/s41597-025-06075-5

Gorgolewski, K. J., Auer, T., Calhoun, V. D., Craddock, R. C., Das, S., Duff, E. P., Flandin, G., Ghosh, S. S., Glatard, T., Halchenko, Y. O., Handwerker, D. A., Hanke, M., Keator, D., Li, X., Michael, Z., Maumet, C., Nichols, B. N., Nichols, T. E., Pellman, J., … Poldrack, R. A. (2016). The brain imaging data structure, a format for organizing and describing outputs of neuroimaging experiments. Scientific Data, 3. 10.1038/sdata.2016.44

Goubran, M., Bernhardt, B. C., Cantor-Rivera, D., Lau, J. C., Blinston, C., Hammond, R. R., de Ribaupierre, S., Burneo, J. G., Mirsattari, S. M., Steven, D. A., Parrent, A. G., Bernasconi, A., Bernasconi, N., Peters, T. M., & Khan, A. R. (2016). In vivo MRI signatures of hippocampal subfield pathology in intractable epilepsy. Human Brain Mapping, 37(3), 1103–1119. 10.1002/hbm.23090

Harris, P. A., Taylor, R., Minor, B. L., Elliott, V., Fernandez, M., O’Neal, L., McLeod, L., Delacqua, G., Delacqua, F., Kirby, J., & Duda, S. N. (2019). The REDCap consortium: Building an international community of software platform partners. Journal of Biomedical Informatics, 95, 103208. 10.1016/J.JBI.2019.103208

Imtiaz, T., Lucas, A., Josyula, M., Petillo, N., Wagenaar, J., Stein, J. M., Das, S., Sinha, N., & Davis, K. A. (2026). A multimodal epilepsy dataset of paired 3-Tesla and 7-Tesla MRI and intracranial EEG. Scientific Data 2026 13:1, *13*(1), 1320-. 10.1038/s41597-026-07540-5

Josephson, C. B., Aronica, E., Beniczky, S., Boyce, D., Cavalleri, G., Denaxas, S., French, J., Jehi, L., Koh, H., Kwan, P., McDonald, C., Mitchell, J. W., Rampp, S., Sadleir, L., Sisodiya, S. M., Wang, I., Wiebe, S., Yasuda, C., & Youngerman, B. (2024). Big data research is everyone’s research—Making epilepsy data science accessible to the global community: Report of the ILAE big data commission. Epileptic Disorders, 00, 1–20. 10.1002/EPD2.20288

Kälviäinen, R., Hadj-Allal, Z., Kirjavainen, J., Roivainen, R., Linnankivi, T., Peltola, J., Eriksson, K., Lamusuo, S., Lähdesmäki, T., Annunen, J., Vieira, P., Tarkiainen, V., Jutila, L., Saarela, A., Kämppi, L., Metsähonkala, L., Gaily, E., Lähde, N., Antinmaa, J., … Sorjonen, P. (2025). Epilepsy care pathway: The Finnish model. Epilepsia Open, 10(1), 177–185. 10.1002/EPI4.13093

Kyyriäinen, J., Della Pietra, A., Torkamani-Azar, M., Gómez-Budia, M., Abushik, P., Novosolova, N., Eronen, H., Narvaez, O., Paasonen, E., Lezhneva, V., Pelkonen, A., Saveleva, L., Huotarinen, A., Belevich, I., Jokitalo, E., Jutila, L., Rauramaa, T., Immonen, A., Leinonen, V., … Sierra, A. (2026). Multimodal approach to characterize surgically removed epileptogenic zone from patients with focal drug-resistant epilepsy: From operating room to wet lab. Epilepsia Open, 11(1), 347–362. 10.1002/EPI4.70174

Lapinlampi, N., Melin, E., Aronica, E., Bankstahl, J. P., Becker, A., Bernard, C., Gorter, J. A., Gröhn, O., Lipsanen, A., Lukasiuk, K., Löscher, W., Paananen, J., Ravizza, T., Roncon, P., Simonato, M., Vezzani, A., Kokaia, M., & Pitkänen, A. (2017). Common data elements and data management: Remedy to cure underpowered preclinical studies. Epilepsy Research, 129, 87–90. 10.1016/j.eplepsyres.2016.11.010

Lhatoo, S. D., Bernasconi, N., Blumcke, I., Braun, K., Buchhalter, J., Denaxas, S., Galanopoulou, A., Josephson, C., Kobow, K., Lowenstein, D., Ryvlin, P., Schulze-Bonhage, A., Sahoo, S. S., Thom, M., Thurman, D., Worrell, G., Zhang, G. Q., & Wiebe, S. (2020). Big data in epilepsy: Clinical and research considerations. Report from the Epilepsy Big Data Task Force of the International League Against Epilepsy. Epilepsia, 61(9), 1869–1883. 10.1111/EPI.16633

Maharathi, B., Mir, F., Hosur, K., & Loeb, J. A. (2023). INTUITION: a data platform to integrate human epilepsy clinical care and support for discovery. Frontiers in Digital Health, 5, 1091508. 10.3389/FDGTH.2023.1091508

Narvaez, O., Kyyriäinen, J., Yon, M., Gröhn, S., Rauramaa, T., Immonen, A., Group, K. E. C. E. S., Gröhn, O., Malm, T., Kälviäinen, R., Tohka, J., & Sierra, A. (2026). Predicting human hippocampal microstructure by frequency-dependent multidimensional MRI. medRxiv, 2026.12.15.26369823. 10.64898/2026.12.15.26369823

Ohta, T., Hananoe, A., Fukushima-Nomura, A., Ashizaki, K., Sekita, A., Seita, J., Kawakami, E., Sakurada, K., Amagai, M., Koseki, H., & Kawasaki, H. (2024). Best practices for multimodal clinical data management and integration: An atopic dermatitis research case. Allergology International, 73(2), 255–263. 10.1016/J.ALIT.2023.11.006

Pelkonen, A., Lezhneva, V., Ryynänen, T., Kreutzer, J., Sitnikova, V., Gómez-Budia, M., Pietra, A. Della, Dougalis, A., Kyyriäinen, J., Torkamani-Azar, M., Eronen, H., Rauramaa, T., Immonen, A., Leinonen, V., Sierra, A., Kälviäinen, R., & Malm, T. (2026). Microelectrode array scaled for human hippocampal slices. Epilepsia Open, 6(7). 10.1002/epi4.70204

Poline, J. B., Kennedy, D. N., Sommer, F. T., Ascoli, G. A., Van Essen, D. C., Ferguson, A. R., Grethe, J. S., Hawrylycz, M. J., Thompson, P. M., Poldrack, R. A., Ghosh, S. S., Keator, D. B., Athey, T. L., Vogelstein, J. T., Mayberg, H. S., & Martone, M. E. (2022). Is Neuroscience FAIR? A Call for Collaborative Standardisation of Neuroscience Data. Neuroinformatics, 20(2), 507–512. 10.1007/S12021-021-09557-0

Saarela, A., Kuronen, V.-J., Timonen, O., Jutila, L., Silvennoinen, K., Kilpeläinen, A., Kirjavainen, J., & Kälviäinen, R. (2026). Genetic testing among patients evaluated for epilepsy surgery. Epileptic Disorders, 00, 1–18. 10.1002/EPD2.70343

Schmidt, C., Boissonnet, T., Dohle, J., Bernhardt, K., Ferrando-May, E., Wernet, T., Nitschke, R., Kunis, S., & Weidtkamp-Peters, S. (2024). A practical guide to bioimaging research data management in core facilities. Journal of Microscopy, 294(3), 350–371. 10.1111/JMI.13317

Schuch, F., Walger, L., Schmitz, M., David, B., Bauer, T., Harms, A., Fischbach, L., Schulte, F., Schidlowski, M., Reiter, J., Bitzer, F., von Wrede, R., Rácz, A., Baumgartner, T., Borger, V., Schneider, M., Flender, A., Becker, A., Vatter, H., … Rüber, T. (2023). An open presurgery MRI dataset of people with epilepsy and focal cortical dysplasia type II. Scientific Data, 10(1). 10.1038/s41597-023-02386-7

Schweinar, A., Wagner, F., Klingner, C., Festag, S., Spreckelsen, C., & Brodoehl, S. (2024). Simplifying Multimodal Clinical Research Data Management: Introducing an Integrated and User-friendly Database Concept. Applied Clinical Informatics, 15(2), 234–249. 10.1055/A-2259-0008

Specchio, N., Auvin, S., Bisulli, F., Demarest, S., Gardella, E., Mwesige, A. K., Nabbout, R., Othman, A. S., Vinayan, K. P., Whitney, R., Wirrell, E., Yamanouchi, H., Yoo, J. Y., Zuberi, S. M., Cross, J. H., & Scheffer, I. E. (2026). How should etiology change the classification of the epilepsies? Report from the ILAE 2021–2025 Terminology Commission. Epilepsia, *00*, 17. 10.1002/EPI.70467

Stevelink, R., Campbell, C., Chen, S., Abou-Khalil, B., Adesoji, O. M., Afawi, Z., Amadori, E., Anderson, A., Anderson, J., Andrade, D. M., Annesi, G., Auce, P., Avbersek, A., Bahlo, M., Baker, M. D., Balagura, G., Balestrini, S., Barba, C., Barboza, K., … Zulfiqar Ali, Q. (2023). GWAS meta-analysis of over 29,000 people with epilepsy identifies 26 risk loci and subtype-specific genetic architecture. Nature Genetics 2023 55:9, *55*(9), 1471–1482. 10.1038/s41588-023-01485-w

Stöber, T. M., Batulin, D., Triesch, J., Narayanan, R., & Jedlicka, P. (2023). Degeneracy in epilepsy: multiple routes to hyperexcitable brain circuits and their repair. Communications Biology 2023 6:1, *6*(1), 479-. 10.1038/s42003-023-04823-0

Sun, C., Jing, J., Turley, N., Alcott, C., Kang, W. Y., Cole, A. J., Goldenholz, D. M., Lam, A., Amorim, E., Chu, C., Cash, S., Junior, V. M., Gupta, A., Ghanta, M., Nearing, B., Nascimento, F. A., Struck, A., Kim, J., Sartipi, S., … Westover, M. B. (2025). Harvard Electroencephalography Database: A comprehensive clinical electroencephalographic resource from four Boston hospitals. Epilepsia. 10.1111/EPI.18487

Taylor, P. N., Wang, Y., Simpson, C., Janiukstyte, V., Horsley, J., Leiberg, K., Little, B., Clifford, H., Adler, S., Vos, S. B., Winston, G. P., McEvoy, A. W., Miserocchi, A., de Tisi, J., & Duncan, J. S. (2025). The Imaging Database for Epilepsy And Surgery (IDEAS). Epilepsia, 66(2), 471–481. 10.1111/EPI.18192

Tchaicha, S., Auvin, S., Beniczky, S., Brunklaus, A., Lagae, L., Perucca, E., Surges, R., Adler, S., Helmstaedter, C., Jansen, F., Rubboli, G., Ryvlin, P., Specchio, N., Trinka, E., Blümcke, I., de Giorgis, V., Kotulska, K., Lesca, G., Malenica, M., … Arzimanoglou, A. (2026). Areas of research priorities in epilepsy: A position paper of the European Reference Network for Rare and Complex Epilepsies, EpiCARE. Epilepsia Open, 11(1), 291–321. 10.1002/EPI4.70210

Waithira, N., Kestelyn, E., Mukaka, M., Phuong, D. N. T., Chotthanawathit, K., Thanh, H. N., Odhiambo, R., Van Nuil, J., & Cheah, P. Y. (2026). Data reuse in global health: perspectives from actors in policy, funding and research. BMJ Global Health, 11(3), e021974. 10.1136/BMJGH-2025-021974

Wang, Z., Guo, J. J., & Lisgaras, C. P. (2026). Common Data Elements for Preclinical High-Frequency Oscillations in Epilepsy. Epilepsy Currents. 10.1177/15357597261491953

Whelan, C. D., Altmann, A., Botía, J. A., Jahanshad, N., Hibar, D. P., Absil, J., Alhusaini, S., Alvim, M. K. M., Auvinen, P., Bartolini, E., Bergo, F. P. G., Bernardes, T., Blackmon, K., Braga, B., Caligiuri, M. E., Calvo, A., Carr, S. J., Chen, J., Chen, S., … Sisodiya, S. M. (2018). Structural brain abnormalities in the common epilepsies assessed in a worldwide ENIGMA study. Brain, 141(2), 391–408. 10.1093/BRAIN/AWX341

Wilkinson, M. D., Dumontier, M., Aalbersberg, Ij. J., Appleton, G., Axton, M., Baak, A., Blomberg, N., Boiten, J. W., da Silva Santos, L. B., Bourne, P. E., Bouwman, J., Brookes, A. J., Clark, T., Crosas, M., Dillo, I., Dumon, O., Edmunds, S., Evelo, C. T., Finkers, R., … Mons, B. (2016). Comment: The FAIR Guiding Principles for scientific data management and stewardship. Scientific Data, 3. 10.1038/sdata.2016.18

Xu, Y. (2026). Event Files are Common, But Semantic Event Metadata Remain Uneven in OpenNeuro BIDS Datasets. Neuroinformatics 2026 24:3, *24*(3), 40-. 10.1007/S12021-026-09797-Y

Zhao, C., Jarecka, D., Covitz, S., Chen, Y., Eickhoff, S. B., Fair, D. A., Franco, A. R., Halchenko, Y. O., Hendrickson, T. J., Hoffstaedter, F., Houghton, A., Kiar, G., Macdonald, A., Mehta, K., Milham, M. P., Salo, T., Hanke, M., Ghosh, S. S., Cieslak, M., & Satterthwaite, T. D. (2024). A reproducible and generalizable software workflow for analysis of large-scale neuroimaging data collections using BIDS Apps. Imaging Neuroscience, 2, 2024. 10.1162/imag_a_00074

