## Supplementary material for "Research data management for multimodal and multiscale focal epilepsies: From clinical acquisition to reproducible analysis pipelines": Online Resource 1

Corresponding authors: mastaneh.torkamani@uef.fi, jussi.tohka@uef.fi


### Supplementary Materials

#### Online Resource 1

ESM_1.pdf includes Supplementary Tables S1-S4 and Supplementary Note S1 covering operational terminology, physical-to-digital linkage, modality coverage, metadata requirements, and cross-cohort semantic harmonization.

##### Supplementary Table S1

Operational terminology and data-state definitions.

| Term | Working Definition |
| --- | --- |
| **Governance and stewardship** | |
| **FAIR principles** | The Findable, Accessible, Interoperable, and Reusable principles governing data life cycle. Accessibility may include authentication and authorization. FAIR does not require unrestricted release of sensitive participant-level data. |
| **Pseudonymization** | Processing in which participant data cannot be attributed to a specific person without additional separately maintained information. In this project, direct identifiers are removed or minimized before downstream research use, and exact surgery dates are retained together with participant linkage only in restricted project records within secure storage. |
| **Data Organization Plan (DOP)** | Project specification for data naming, directory structure, `sourcedata/rawdata/derivative` separation, modality-specific organization, and documentation of BIDS and conventions to preserve tissue and data provenance. |
| **Data Protection Plan (DPP)** | Project specification for secure handling of sensitive personal data, including pseudonymization at source, storage, transfer, sharing, backup, external processing, and disclosure-risk mitigation. Operationally, the DPP |

| | |
| --- | --- |
| | also specifies which linkage information may be communicated together and which combinations must remain restricted to controlled project records. |
| **Description, relationships, and validation of data** | |
| **Metadata** | Information required to interpret, locate, link, and reuse a clinical record, biological specimen, acquisition parameter, variable definition, QC information, or processing of a research data object. |
| **Linkage** | Explicit and verifiable relationships connecting clinical records, surgical and tissue entities, acquisitions, and research data objects across data lifecycle. In this framework, linkage preserves provenance among objects derived from each participant through a pseudonymous code, and includes participant-to-clinical-event, participant-to-surgery, surgery-to-specimen, specimen-to-acquisition, acquisition-to-source-data, and derivative-to-analysis-run relationships. This usage is broader than the conventional record linkage (RL) (Eisinger-Mathason et al., 2025), which identifies records from different sources that refer to the same individual. |
| **Provenance** | Documented origin and history of an object, including the sequence of relationships and transformations explaining where it was generated and how it became transformed. In this framework, provenance spans clinical and surgical events, tissue handling, dissection and allocation, experimental acquisition, digital files, and computational processing. |
| **BIDS** | Brain Imaging Data Structure, a community-developed standard for organization and metadata description of supported neuroscience datasets. BIDS is used where applicable in this project; documented project-specific conventions are used where existing specifications do not fully represent the required modality or relationship. |
| **Harmonization** | Explicit mapping of heterogeneous source variables or metadata into common analysis-oriented representations while retaining source definitions and the mapping decisions. |
| **Quality control (QC)** | Defined manual or automated checks of clinical and demographic variables, acquired research data, metadata, linkage, or processing outputs before their acceptance for subsequent analysis or release. QC status and relevant decisions are retained as provenance where implemented. QC status does not determine whether an acquisition is retained or represented in the RDM record. |
| **Data acquisition and analysis states** | *Allocated/planned* indicates that tissue was assigned to a modality but acquisition has not been conducted; *acquired* indicates that a measurement, image, recording, or assay was generated; *repository deposition and linkage* indicates that the corresponding source data are present in the research repository and can be traced to their parent participant, surgical event, specimen, and acquisition as applicable; *QC status* records technical assessment independently of acquisition status; and *analysis-eligible* indicates that modality- and analysis-specific inclusion requirements have been satisfied. Failure to satisfy a later state does not erase an earlier state from the RDM record. |
| **Data and computational layers** | |
| **Source data (`sourcedata`)** | Original exports of minimal clinical variables and demographic information as well as instrument-source data entering controlled research storage before harmonization, reconstruction, or file-format conversion. Source objects, their native filenames, and directory relationships - if required for instrument/software compatibility, are preserved for at least 10 years and are not overwritten. Project identifiers and provenance may instead be represented at the enclosing directory or metadata level. |

| | |
| --- | --- |
| **Standardized research representation data (`rawdata`)** | Data curated into project’s standardized research organization after format conversion, such DICOM-to-BIDS-organized NIfTI images and accompanying metadata in `JSON` format. |
| **Derivatives (`derivatives`)** | Processed or analytically derived outputs generated from standardized research representation `rawdata` or preceding `derivatives`. Participant-level derivatives are maintained separately from group-level outputs; group-level derivatives are further organized as `unimodal` or `multimodal` analyses. |
| **Scripts and workflows (`scripts`)** | Version-controlled scripts, workflow definitions, configurations, and software/container environments used to transform or analyze data. |
| **Analysis run** | One execution of a defined computational workflow using identifiable input data, software/environment, and configuration, producing a corresponding set of logs, QC information, and outputs. |

#### Supplementary Table S2

Modality-specific linkage and verification procedures.

| Domain | Linkage relationship | Supporting records and considerations |
| --- | --- | --- |
| ***In vivo* MRI** | Participant → imaging session → acquisition → source data and associated recordings | Participant/session identifiers, source-series metadata, acquisition/run identifiers, and records linking physiological signals or companion files to the corresponding MRI acquisition |
| **Neuronavigation** | Surgical event → localization record → reference imaging | Surgery identifier, reference image, coordinate system, localization markers, and transformation or export records |
| **Surgical tissue allocation** | Surgical event → specimen → slice or tissue piece → allocated modality | Tissue-allocation records documenting anatomical source, laterality, orientation, slice order, position/thickness where applicable, subdivisions, and residual pieces |
| ***Ex vivo* MRI** | Specimen → acquisition → source dataset | Specimen identifier, orientation, tissue condition, imaging session, and native acquisition references |
| **MEA and patch-clamp electrophysiology** | Specimen/slice → acquisition → recording | Allocation records, laboratory acquisition identifiers, recording references, and native-file associations |
| **Histology and microscopy, including EM** | Specimen → slice/section → slide, block, or image acquisition | Allocation records, section positions, stain or preparation information, slide/block identifiers, and image references; multiple sections may contribute to one image or slide |
| **Proteomics and sequencing** | Specimen/piece/slice → assay sample → library or section, where applicable → batch/run → source dataset | Tissue-allocation records, sample sheets, assay identifiers, batch/run metadata, and controlled crosswalks; one batch may contain material from multiple specimens or participants |

*Note.* Supplementary Table S2 identifies the records required to establish physical-to-digital provenance. The presence of a supporting record does not necessarily indicate that every individual relationship has undergone independent verification. Modality-specific transformations, computational environments, and QC procedures are reported in Table 2.

#### Supplementary Table S3

Aggregate modality coverage in the surgical cohort including 35 patients recruited by 1 May 2026. Coverage was assessed by 1 November 2026 from participant-organized source-data records or separate laboratory records for batch-organized molecular assays, as indicated. Values represent unique participants with documented modality-specific data or acquisition evidence (n/35), not necessarily source-data deposition in the project repository. Linkage verification, technical QC, and analysis eligibility were assessed separately.

| Component or modality | Participants with documented modality-specific acquisition or source-data evidence (n/35, %) | Evidence source |
| --- | --- | --- |

| | | |
| --- | --- | --- |
| **Clinical metadata and surgery records** | 35/35 (100.0%) | Sourcedata audit |
| **Diagnostic MRI** | 35/35 (100.0%) | Sourcedata audit |
| **Research-protocol *in vivo* MRI** | 24/35 (68.6%) | Sourcedata audit |
| **Notes** | 35/35 (100.0%) | Sourcedata audit |
| **Media** | 28/35 (80.0%) | Sourcedata audit |
| **Intraoperative Neuronavigation** | 14/35 (40.0%) | Sourcedata audit |
| **Diagnostic histology** | 12/35 (34.3%) | Sourcedata audit |
| **Ex vivo MRI** | 18/35 (51.4%) | Sourcedata audit |
| **Research Histology and IHC** | 17/35 (48.6%) | Sourcedata audit |
| **Electron microscopy** | 18/35 (51.4%) | Sourcedata audit |
| **Calcium imaging** | 5/35 (14.3%) | Sourcedata audit |
| **MEA, including Hippo-MEA** | 18/35 (51.4%) | Sourcedata audit |
| **Patch clamp** | 14/35 (40.0%) | Sourcedata audit |
| **Organotypic culture** | 7/35 (20.0%) | Sourcedata audit |
| **Proteomics** | 5/35 (14.3%) | Sourcedata audit |
| **Single-nucleus RNA sequencing (snRNA-seq)** | 8/35 (22.9%) | Laboratory records |
| **Spatial transcriptomics** | 7/35 (20.0%) | Laboratory records |

#### Supplementary Table S4

Framework metadata requirements by data domain.

| Domain | Framework metadata by domain |
| --- | --- |
| **Clinical** | Source system; variable version; assessment date; status/finality; reviewer; missingness reason |
| ***in vivo* MRI** | Scanner manufacturer/model; field strength; coil; sequence and acquisition parameters (e.g., repetition time (TR), echo time (TE), voxel size, and phase-encoding direction); DICOM identifiers or native acquisition references; associated physiological recordings and acquisition logs where applicable; conversion software and metadata. |
| **Neuronavigation** | Reference image; coordinate system; clip/event label; timestamp; video metadata; export software; transformation if applied |
| **Tissue handling** | Surgery and specimen IDs; anatomical label; side; orientation; resection time; solution; temperature; transfer times; deviations |
| ***ex vivo* MRI** | Specimen condition; container; scanner/coil; sequence; voxel size; orientation; fixation/solution; registration target; QC |
| **Electrophysiology** | Device and recording configuration, electrode/channel map, sampling rate, reference, filters, bath solution, temperature, stimulation protocol, event annotations, acquisition and processing parameters, software versions, and recording QC, where applicable. |
| **Microscopy/histology** | Specimen/slice ID; stain/label; instrument; objective; pixel size; z-step; depth; orientation; image format; annotation version; QC |
| **Omics** | Specimen/sample ID; preparation; extraction; batch; platform; library/run ID; reference genome/database; raw data location; QC |
| **Derivative** | Input IDs/checksums; pipeline and version; code version or script identifier, where available; container; configuration; date; operator; output checksum; QC state |

Elements reflect the project RDM specification; availability and applicability vary by modality, acquisition, and processing workflow.

### Supplementary Note S1.

**Scope and source datasets**. We developed the analysis-oriented harmonization schema (AHS) to support reproducible analyses across the EpiBiomarker multimodal surgical subcohort and two public datasets from preoperative structural MRI images of focal epilepsies, the Bonn (Schuch et al., 2023) and IDEAS I (Taylor et al., 2025). The AHS here represents a selected analytical view rather than the reproduction of source databases and complements the detailed operational project dictionary (OPD) used for local clinical-research data management. The three source datasets differed in variable naming, categorical encoding, temporal representation, clinical granularity, and classification scores for available follow-up. Harmonization therefore retained source information and explicit mapping decisions rather than assuming direct equivalence across cohorts. Cohort-specific Python workflows mapped source variables to AHS. Exact numeric ages were retained where available; source-reported categorical ranges were preserved separately and mapped to documented harmonized age categories where required. Derived variables, including epilepsy duration, were calculated only when compatible source values were available.

**Harmonization conventions**. Clinically distinct concepts were kept separate during harmonization. Imaging- or clinically defined etiology was represented independently from postoperative histopathology. Surgical information was decomposed into performed status, laterality, anatomical target, procedure class, additional components, reoperation status, and a source-preserving detail field. Postoperative seizure outcomes retained their original Engel or ILAE classification rather than being numerically converted across scales; follow-up time and outcome scale were retained alongside the harmonized value. MRI scanner and acquisition metadata were obtained preferentially from BIDS JSON or DICOM-derived technical metadata where available.

**Semantic validation**. Semantic validation was incorporated into the harmonization workflow. Required analytical fields were checked for completeness and missingness, mappings were compared with retained source representations, and ambiguous clinical classifications or rule-based mappings were flagged for expert review rather than resolved automatically. Selected local REDCap fields originate from or correspond to concepts represented in the EpiCARE Registry template (https://epi-care.eu/working-group/wg12-registry). However, as the EpiCARE Registry template is distributed exclusively to member institutions and remains under revision, their field-level Registry wording and coding are not reproduced in the publicly shareable schema.

**Machine-readable schema.** The AHS v1.0 is provided in JSON format (Online Resource 2). It defines harmonized analytical variables and permitted representations without reproducing participant-level observations, identifiable clinical information, or protected source-system vocabulary. Cohort-specific transformation workflows retain the mapping rules and review decisions required to reproduce the harmonized analytical tables. Representative variable definitions are provided below.

| Domain | Harmonized variable | Definition | Permitted representation | Provenance/mapping note |
| --- | --- | --- | --- | --- |
| **Demographic** | sex | sex variable as defined for analysis | F / M / U | source definition retained |
| **Demographic** | age_scan_years | age at MRI acquisition | numeric | exact where available |
| **Clinical** | age_onset_years | age at seizure onset | numeric | exact where available |
| **Etiology** | etiology | imaging/clinical structural etiology | HS / FCD / tumor / encephalocele / dual / other | kept separate from pathology |
| **Pathology** | pathology | postoperative histopathological category | harmonized categories | source diagnosis retained |
| **Lesion** | lesion_side | lesion laterality | L / R / B / U | imaging/clinical source |
| **Surgery** | op_class | standardized resection class | lesionectomy / lobectomy / | derived with retained source detail |

| | | | | |
|---|---|---|---|---|
| | | | cortectomy / disconnection / ... | |
| **Surgery** | reoperation | primary surgery vs reoperation | 0 / 1 | surgical record |
| **Outcome** | outcome_1y | postoperative seizure outcome at one year | source scale retained | Engel/ILAE provenance |
| **MRI** | scanner_vendor | scanner manufacturer | Siemens / GE / Philips / other | preferably sidecar-derived |
| **MRI** | scanner_model | scanner model | text | source metadata |
| **MRI** | scanner_field_strength | field strength | 1.5T / 3T / 7T / ... | technical metadata |

### Supplementary References


Eisinger-Mathason, T. S. K., Leshin, J., Lahoti, V., Fridsma, D. B., Mucaj, V., & Kho, A. N. (2025). Data linkage multiplies research insights across diverse healthcare sectors. *Communications Medicine 2025 5:1*, *5*(1), 58-. https://doi.org/10.1038/s43856-025-00769-y

Schuch, F., Walger, L., Schmitz, M., David, B., Bauer, T., Harms, A., Fischbach, L., Schulte, F., Schidlowski, M., Reiter, J., Bitzer, F., von Wrede, R., Rácz, A., Baumgartner, T., Borger, V., Schneider, M., Flender, A., Becker, A., Vatter, H., ... Rüber, T. (2023). An open presurgery MRI dataset of people with epilepsy and focal cortical dysplasia type II. *Scientific Data*, *10*(1). https://doi.org/10.1038/s41597-023-02386-7

Taylor, P. N., Wang, Y., Simpson, C., Janiukstyte, V., Horsley, J., Leiberg, K., Little, B., Clifford, H., Adler, S., Vos, S. B., Winston, G. P., McEvoy, A. W., Miserocchi, A., de Tisi, J., & Duncan, J. S. (2025). The Imaging Database for Epilepsy And Surgery (IDEAS). *Epilepsia*, *66*(2), 471–481. https://doi.org/10.1111/EPI.18192
