## Supplementary material for "Research data management for multimodal and multiscale focal epilepsies: From clinical acquisition to reproducible analysis pipelines": Online Resource 3

### Public Data Organization Plan (DOP)


Mastaneh Torkamani-Azar and Jussi Tohka
A. I. Virtanen Institute for Molecular Sciences
Faculty of Health Sciences, University of Eastern Finland
Kuopio, Finland
Email: mastaneh.torkamani@uef.fi, jussi.tohka@uef.fi
ORCID: 0000-0001-6172-7842, 0000-0002-1048-5860


Repository: https://github.com/Epibiomarker-Brain/rdm-framework

**Public DOP, Version 1.1, December 21, 2026.**

The public DOP derives from the internal KUH-UEF Data Organization Plan established in November 2022 and progressively extended to support multimodal and multiscale research. Public versions are maintained independently of the controlled operational edition.

**Table 1. Revision history.**

| Date | Version | Editor / contributor | Summary |
| --- | --- | --- | --- |
| **Nov. 2022-2026** | Internal | Jussi Tohka; Mastaneh Torkamani-Azar | Establishment and progressive extension of the KUH-UEF RDM framework. |
| **Nov. 2026** | 0.1 | Mastaneh Torkamani-Azar (MTA) | Initial public specification derived from the internal DOP. |
| **9 Dec. 2026** | 0.2 | MTA | DMP alignment; governance, semantic harmonization, and cross-modal documentation. |
| **14 Dec. 2026** | 0.3 | MTA | Pre-release alignment with the internal DOP, including manual lesion segmentation and reference-image linkage. |

| Date | Version | Editor / contributor | Summary |
| --- | --- | --- | --- |
| **15 Dec. 2026** | 1.0 | MTA | First complete public specification: repository structure, lesion annotations, modality-agnostic documentation, multiomics, metadata, OPD/AHS, and governance roles. |
| **21 Dec. 2026** | 1.1 | MTA | Fixed affiliations for one co-author |


**License and reuse:** This document is licensed under the Creative Commons Attribution 4.0 International License (CC BY 4.0). Reuse, adaptation, and redistribution are permitted with appropriate attribution, a reference to the original resource, and an indication of any modifications.

https://creativecommons.org/licenses/by/4.0/


### 1. Purpose and scope

This public data organization plan (DOP) describes how research data and provenance are organized in multimodal and multiscale focal drug-resistant epilepsy research at Kuopio University Hospital (KUH) and the University of Eastern Finland (UEF). The framework was developed during the Erkko-funded project (2022-2026) and supports continued research in EpiBiomarker-Brain. The EpiBiomarker multimodal surgical subcohort and separately recruited healthy reference volunteers are distinct groups.

The DOP defines the data layers, naming conventions, metadata requirements, specimen and acquisition linkage, and processing records used by the research data management (RDM) framework. It complements the clinical-to-laboratory standard operating procedure (SOP; Kyyriäinen et al., 2026) and associated RDM manuscript. All examples use synthetic labels or placeholders. The public specification contains no participant-level records or actual linkage keys.

The project Data Management Plan (DMP) defines lifecycle commitments; the controlled Data Protection Plan (DPP) and internal DOP define protection and operational organization. Published SOPs and methods describe clinical and laboratory procedures. This public DOP specifies the reusable organizational framework. Access to controlled data is governed separately by consent, permits, and institutional procedures. The public repository is https://github.com/Epibiomarker-Brain/rdm-framework.

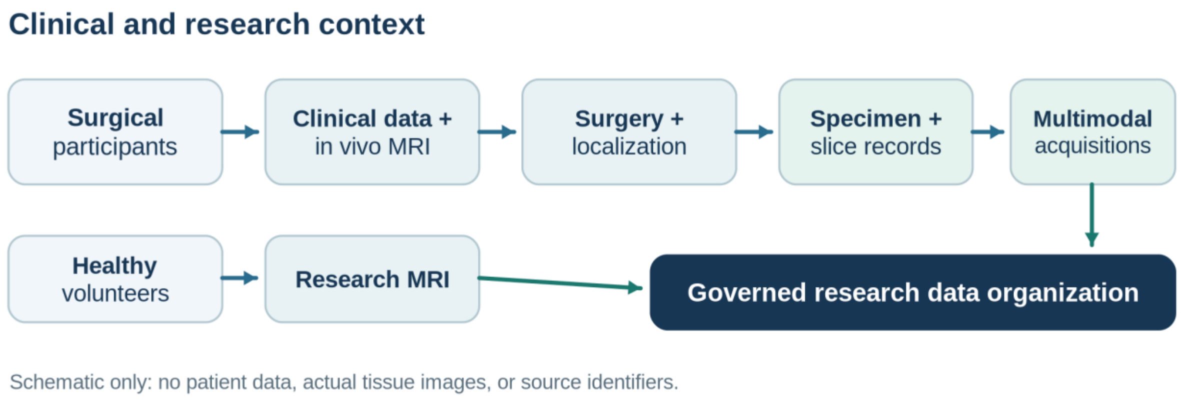


**Figure 1.** Clinical-to-laboratory research pathway and RDM scope, based on Kyyriäinen et al. (2026).

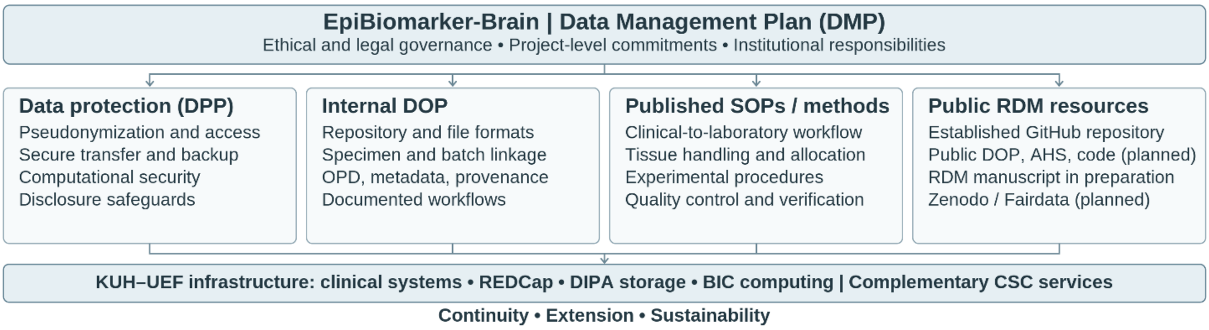


**Figure 2.** KUH-UEF RDM ecosystem supporting EpiBiomarker-Brain (adapted from the project DMP). Complementary services and additional public resources are governed by applicable authorizations.

### 2. Design principles

1. **Preserve source data.** Primary acquisitions, instrument-native directory structures, and necessary companion files are retained without destructive renaming when software compatibility or provenance depends on them.
2. **Standardize deliberately.** Use Brain Imaging Data Structure (BIDS) organization for suitable neuroimaging acquisitions; use documented project conventions when a modality, specimen relationship, or instrument format cannot be fully represented by the applicable standard.
3. **Separate data from linkage.** Internal participant, surgical-event, specimen, slice, acquisition, and sequencing identifiers remain connected through controlled records; public descriptions show only the schema and fully synthetic examples.
4. **Maintain processing provenance.** Converted or derived outputs refer to their source inputs, software and workflow versions, relevant parameters, quality-control (QC) records, and execution context.
5. **Separate presence from quality.** Record acquisition availability, linkage verification, technical QC, and downstream analysis eligibility separately; supplement automated checks with human verification at ambiguous transitions.
6. **Minimize public disclosure.** Publication of a pseudonym or sample label can create linkage risk across papers. Reusable specifications can be public while real participant-level identifiers and crosswalks remain controlled.

### 3. Data layers and logical repository structure

The repository separates original acquisitions and approved exports, standardized research representations, computational derivatives, and workflow records. A research data object may have source, standardized, and derived representations. Preserve vendor-native bundles, companion files, headers, and metadata without destructive renaming; maintain traceable associations between representations. The project-root-relative structure describes these relationships independently of physical storage locations.

**Table 2. Repository layers.**

| Layer | Role | Publicly documented practice |
| --- | --- | --- |
| **sourcedata/** | Original or approved source exports and instrument-native acquisitions | Preserve original data, companion files, and necessary acquisition context. |

| Layer | Role | Publicly documented practice |
|---|---|---|
| **analysis/rawdata/** | Standardized research representations | Store converted/exported data using validated BIDS representations where applicable, or documented modality-specific conventions; retain original manual annotations used as research inputs. |
| **analysis/derivatives/** | Processed outputs | Separate participant-level from group-unimodal and group-multimodal results, retaining links to upstream inputs. |
| **scripts/** | Reproducible workflows | Version-controlled scripts, configurations, conversion procedures, and documentation, where releasable. |

Infrastructure and access. Research data are maintained in authorized institutional environments. Access to clinical source systems and structured clinical records is separately authorized from access to the research repository. Institutional research storage supports local computation; complementary national computing resources, including CSC HPC and Sensitive Data Services, are available subject to data classification and applicable authorizations. General HPC is not automatically suitable for sensitive data. Backup and recovery arrangements are service-specific and distinct from long-term preservation.

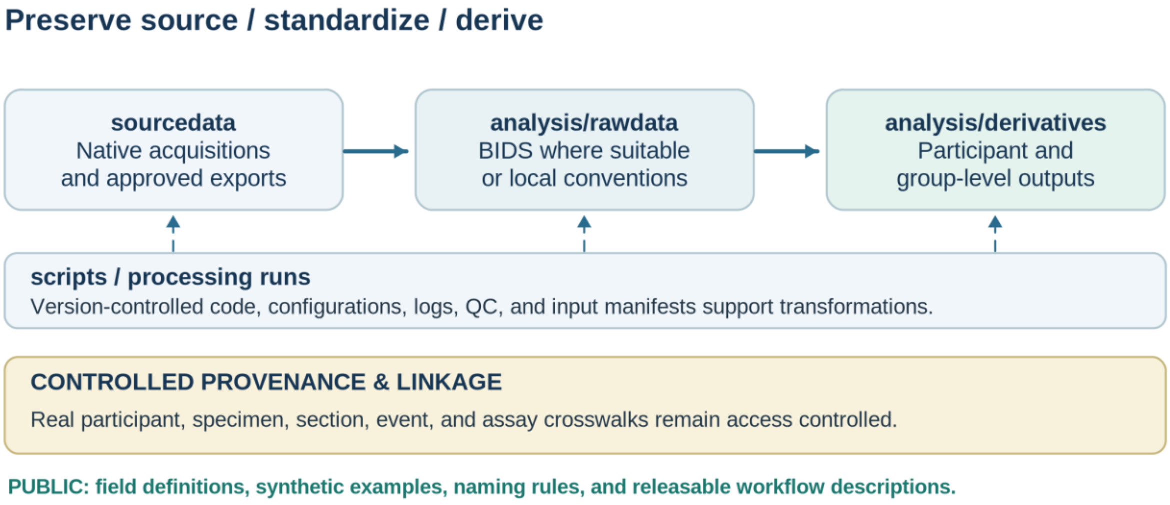



**Figure 3.** Source preservation, standardized representations, derivatives, execution records, and controlled provenance.

#### 3.1 Logical directory structure

The logical repository tree organizes most source acquisitions by participant and surgical event, while sequencing and other shared assays retain batch- or run-level organization. Controlled records link contributing samples, participants, and shared acquisitions. Optional branches reflect modality availability and acquisition context; batch-organized datasets may reside in separate authorized storage. BIDS applies to validated representations, alongside documented project-specific conventions.

Filename abbreviations used in the tree: D = sub-EXAMPLE_ses-invivoMRIdiagnosticYYYYMMDD; R = sub-EXAMPLE_ses-invivoMRI. Expand these prefixes in filenames. Diagnostic session directories retain the hyphenated date, while filenames use the compact date (Section 4.1). All identifiers and dates in the examples are placeholders.

```
project-root/
├── sourcedata/
│   ├── sub-EXAMPLE-YYYY-MM-DD/
```

```
│   │   ├── CalciumImaging/
│   │   ├── ElectronMicroscopy/
│   │   ├── Histopathology/
│   │   ├── IHC/
│   │   ├── invivoMRI_Diagnostic/
│   │   ├── invivoMRI/
│   │   ├── Neuronavigation/
│   │   ├── exvivoMRI/
│   │   │   └── Media/
│   │   │       ├── fixed_tissue/
│   │   │       ├── fresh_tissue/
│   │   │       └── polycam/
│   │   ├── MEA/
│   │   ├── PatchClamp/
│   │   ├── OrganotypicCulture/
│   │   ├── Media/
│   │   │   ├── Transportation/
│   │   │   ├── Pathology/
│   │   │   └── Slicing/
│   │   ├── PolyCam/
│   │   └── Notes/
│   ├── Proteomics/
│   ├── SingleCellSequencing/
│   └── Slide-seq/
├── analysis/
│   ├── rawdata/
│   │   └── sub-EXAMPLE/
│   │       ├── ses-invivoMRIdiagnostic-YYYY-MM-DD/
│   │       │   ├── anat/
│   │       │   │   ├── D_MPRAGE_T1w.<nii.gz/json>
│   │       │   │   ├── D_3DFLAIR_T2w.<nii.gz/json>
│   │       │   │   ├── D_run-<run>_SWI.<nii.gz/json>
│   │       │   │   └── D_run-<run>_TSE.<nii.gz/json>
│   │       │   ├── func/
│   │       │   │   └── D_run-<run>_fMRI.<nii.gz/json>
│   │       │   └── lesion_mask/
│   │       │       └── D_run-<run>_lesion_mask.nii.gz
│   │       ├── ses-invivoMRI/
│   │       │   ├── anat/
│   │       │   │   ├── R_T1w.<nii.gz/json>
│   │       │   │   ├── R_3D_T1w.<nii.gz/json>
│   │       │   │   └── R_ND_T1w.<nii.gz/json>
│   │       │   ├── dwi/
│   │       │   │   ├── R_run-<run>_MD.<nii.gz/json>
│   │       │   │   ├── gwf/
│   │       │   │   ├── logs/
│   │       │   │   └── preprocessing/
│   │       │   ├── fmap/
│   │       │   │   └── R_run-<run>_fmap.<nii.gz/json>
│   │       │   ├── func/
│   │       │   │   ├── R_BOLD.<nii.gz/json>
│   │       │   │   └── R_BOLD_mc.<nii.gz/json>
│   │       │   └── mreg/
│   │       ├── ses-exvivoMRI/
│   │       │   ├── <l/r>ctx/
│   │       │   │   ├── anat/
│   │       │   │   │   ├── sub-EXAMPLE_part-mag_<lowres/highres>_<T1w/T2w>.nii.gz
│   │       │   │   │   └── sub-EXAMPLE_part-mag_<lowres/highres>_<T1map/T2map>.nii.gz
│   │       │   │   ├── dwi/  (bval/bvec files)
│   │       │   │   └── mddr/
│   │       │   │       └── ni_xps/
│   │       │   ├── <l/r>hc/
│   │       │   └── <l/r>amg/
│   │       └── ses-MEA/
│   │           └── MEA filename pattern (see Section 5.2)
│   └── derivatives/
│       ├── sub-EXAMPLE/
│       │   └── ses-invivoMRI/
│       ├── group-unimodal/
│       │   ├── CAT12/
│       │   ├── freesurfer_recon/
```

```
│       │   └── hpun2/
│       └── group-multimodal/
└── scripts/
    └── modality-or-workflow/
```

The source-media subfolders are optional; capitalization may vary across historical records. Shared sequencing and other batch-level source acquisitions are not assigned to a single participant folder. Sample-to-participant and acquisition linkage is maintained through controlled lookup records (Sections 4 and 8). Dates in source folders refer to the surgical event; diagnostic session dates refer to image acquisition. Actual identifiers, dates, linkage records, and protected metadata remain controlled. Preserve native names and validate applicable BIDS representations separately.

### 4. Naming conventions, entities, and linkage

The RDM framework links several levels: participant → clinical or surgical event → specimen → section or slice allocation → acquisition → source dataset → standardized dataset → derivative → analysis run. Not every record has every level. For example, reference MRI from healthy volunteers has participant, acquisition, and processing provenance but no surgical specimen.

Provenance relationships are not necessarily one-to-one. A participant may contribute multiple specimens or acquisitions, while a shared experimental batch may contain samples from several participants. These many-to-many relationships are preserved through controlled sample, acquisition, and batch-level records rather than inferred from directory structure alone.

Internal identifiers are pseudonymous rather than anonymous. The controlled identifier and lookup system can connect clinical information with research imaging, surgical events, anatomical specimens, physical subdivisions, and sequencing libraries. The public DOP describes the relationship types without disclosing actual keys.

#### 4.1 Naming conventions

Use identifiers, sessions, and acquisition labels consistently within a data representation; retain instrument-native names where renaming would break source associations. Underscores separate meaningful filename fields, while hyphens separate keys from values or components of local labels.

**Table 3. Naming entities and interpretation.**

| Element | Definition | Interpretation |
| --- | --- | --- |
| **sub-<label>** | Pseudonymous participant label. | The local sub-ES<code> convention is illustrated using sub-EXAMPLE. |
| **<date-of-surgery>** | Date of the relevant surgical procedure (YYYY-MM-DD). | YYYY-MM-DD in the surgical-event folder convention. Distinguish surgery, diagnostic acquisition, and processing dates. |
| **YYYY-MM-DD / YYYYMMDD** | Hyphenated event/acquisition date; compact acquisition date in diagnostic filenames. | Surgery, acquisition, and processing dates have distinct meanings. |
| **ses-<label>** | Acquisition or experimental session. | Distinguishes longitudinal or repeated measurements. |
| **run-<index>** | Repeated acquisition identifier; for lesion masks use the reference T1 run where applicable. | Identifies the applicable source run, including the T1 reference run for annotations. |

| Element | Definition | Interpretation |
| --- | --- | --- |
| **ses-D01 / ses-D07** | First/seventh postoperative recording day in the MEA culture convention. | Preserve the reference surgical event. |
| **lctx / rctx; lhc / rhc; lamg / ramg** | Left/right cortex, hippocampus, amygdala. | Anatomical origin and laterality. |
| **p600-p1200; n…** | Positive or negative spatial interval (µm) relative to a designated tissue reference plane. | Use orientation/allocation records; sign does not establish a laboratory assignment. |
| **N1 / N2** | Piece or capture label. | Verify the physical meaning against specimen records. |

Diagnostic session directories retain a hyphenated acquisition date (ses-invivoMRIdiagnostic-YYYY-MM-DD), whereas the session component of filenames uses the compact date (ses-invivoMRIdiagnosticYYYYMMDD) to support the project’s Snakemake filename-parsing conventions. The two forms identify the same acquisition session. Preserve the relevant run identifier and verify the exact source-series mapping.

#### 4.2 Synthetic naming examples

```
# Research MRI representation
analysis/rawdata/sub-EXAMPLE/ses-invivoMRI/anat/
  sub-EXAMPLE_ses-invivoMRI_T1w.nii.gz
  sub-EXAMPLE_ses-invivoMRI_T1w.json
# Diagnostic acquisition: folder and filename date formats
analysis/rawdata/sub-EXAMPLE/ses-invivoMRIdiagnostic-YYYY-MM-DD/anat/
  sub-EXAMPLE_ses-invivoMRIdiagnosticYYYYMMDD_MPRAGE_T1w.nii.gz
  sub-EXAMPLE_ses-invivoMRIdiagnosticYYYYMMDD_3DFLAIR_T2w.nii.gz
# Specimen relationship
participant: sub-EXAMPLE
specimen: SPECIMEN-EXAMPLE
slice: SLICE-EXAMPLE-A
acquisition: ACQ-EXAMPLE-01
modality: MEA
```

The examples represent local filename conventions, not actual participant records. Validated BIDS datasets follow the applicable BIDS entity, suffix, and metadata rules.

### 5. Modality-specific organization

The modality-specific patterns below define source preservation, standardized and derived representations, and the metadata needed to interpret their relationships. Requirements apply where the corresponding modality is acquired.

**Table 4. Data organization by modality.**

| Modality or record | Source organization | Standardized or derived organization and essential context |
| --- | --- | --- |
| **In vivo research MRI** | Preserve scanner-native DICOMs and reference files. | Anatomical, diffusion, field-map, functional, and local extensions; retain conversion settings, sidecars, and logs; validate BIDS representations. |
| **Diagnostic MRI** | Preserve authorized clinical exports and source series. | Session-aware standardized representations with explicit acquisition provenance; restricted date mapping is not public. |
| **Manual lesion masks** | Preserve original manually curated NIfTI annotations with exact reference image linkage. | Session-specific lesion_mask/; transformed or resampled masks are separate derivatives. |
| **Ex vivo MRI** | Preserve tissue-specific native data and companion files. | Project-level specimen/laterality organization and image metadata; source orientation and tissue reference links retained. |
| **Neuronavigation and intraoperative records** | Preserve approved exports, source videos, and reference imaging. | Coordinate reference, orientation, source image, and transformation records remain controlled. |
| **Histology and immunohistochemistry** | Preserve vendor slide files and companion records. | Track anatomical source, section position, staining, imaging mode, acquisition parameters, and QC; apply modality-specific metadata requirements. |
| **MEA and patch-clamp electrophysiology** | Preserve raw recordings, protocols, and software-required native bundles. | Link recordings to allocated specimens and slices and retain relevant recording and preprocessing parameters. |
| **Organotypic cultures, electron microscopy, and proteomics** | Preserve modality-native source records and preparation/acquisition context. | Link outputs to allocated samples, laboratory protocol versions, and the applicable assay-specific QC. Use modality-specific conventions. |
| **Single-nucleus RNA sequencing and spatial transcriptomics** | Preserve sequencing- or instrument-native data in controlled modality-specific areas. | Maintain sample/library/section crosswalks and processing provenance under controlled access; see Section 8. |
| **Modality-agnostic media, notes, and photogrammetry** | Preserve source photos, videos, models, and cross-modal records. | Link to surgical event, specimen, tissue state, orientation, and acquisition; retain controlled records. See Section 6. |

#### 5.1 Imaging conversion and metadata verification

In vivo MRI conversion uses documented configurations (including dcm2bids) to generate NIfTI representations and metadata sidecars where applicable. Retain source DICOM series, conversion mappings and configurations, software versions, output paths, logs, and QC/validation results. Diagnostic MRI exports may include several acquisitions and runs from one session. Match the exact source acquisition before processing.

```
# Representative additional diagnostic series
sub-EXAMPLE_ses-invivoMRIdiagnosticYYYYMMDD_run-<run>_SWI.nii.gz
sub-EXAMPLE_ses-invivoMRIdiagnosticYYYYMMDD_run-<run>_TSE.nii.gz
sub-EXAMPLE_ses-invivoMRIdiagnosticYYYYMMDD_run-<run>_fMRI.nii.gz
# Representative research MRI labels
sub-EXAMPLE_ses-invivoMRI_3D_T1w.nii.gz
sub-EXAMPLE_ses-invivoMRI_ND_T1w.nii.gz
sub-EXAMPLE_ses-invivoMRI_run-<run>_MD.nii.gz
```

```
sub-EXAMPLE_ses-invivoMRI_run-<run>_fmap.nii.gz
sub-EXAMPLE_ses-invivoMRI_BOLD.nii.gz
sub-EXAMPLE_ses-invivoMRI_BOLD_mc.nii.gz
```

For ex vivo MRI, retain specimen/laterality context, source orientation, scanner/coil and sequence, tissue reference plane, and reconstruction/registration history. Native diffusion, parameter-map, and modality-specific outputs remain linked to the imaged piece.

```
# Representative ex vivo MRI patterns
analysis/rawdata/sub-EXAMPLE/ses-exvivoMRI/<l/r>ctx/anat/
  sub-EXAMPLE_part-mag_<lowres/highres>_<T1w/T2w>.nii.gz
  sub-EXAMPLE_part-mag_<lowres/highres>_<T1map/T2map>.nii.gz
```

##### 5.1.1 Manual lesion segmentation and reference-image linkage

Manual lesion masks are maintained as image-specific research annotations for one selected preoperative diagnostic MRI session per participant, where available.

Lesions are delineated using FSLeyes in the three orthogonal imaging planes, primarily based on FLAIR and T1-weighted images. Where surgical information is available, postoperative MRI may provide additional anatomical reference.

The epilepsy imaging protocol acquired closest to surgery is generally selected from the preoperative acquisitions available at the time of segmentation. Consequently, existing masks may not correspond to the most recent preoperative MRI subsequently available in the repository.

Original manual annotations are retained alongside the corresponding standardized diagnostic acquisitions as inputs to subsequent analytical workflows. This is a project-specific data-layer convention; transformed or resampled annotations are stored separately as derivatives, with their reference geometry and transformation history documented.

```
analysis/rawdata/sub-EXAMPLE/ses-invivoMRIdiagnostic-YYYY-MM-DD/lesion_mask/
  sub-EXAMPLE_ses-invivoMRIdiagnosticYYYYMMDD_run-<index>_lesion_mask.nii.gz
```

The run identifier refers to the T1-weighted reference acquisition, not the order of mask creation. Include it where applicable; historical filenames may omit the run (e.g., sub-EXAMPLE_ses-invivoMRIdiagnosticYYYYMMDD_lesion_mask.nii.gz). Document the exact reference image, supporting FLAIR and postoperative MRI where used, software version, delineation date, geometry, and QC status in controlled metadata or an equivalent inventory.

Before analysis, verify the mask against its exact reference image and run, including image dimensions, voxel sizes, orientation, affine geometry, and visual anatomical alignment. For legacy masks without an explicit run identifier, establish the reference from controlled provenance records rather than assigning a run retrospectively without evidence. Distinguish mask availability from confirmed lesion absence.

#### 5.2 Tissue and electrophysiology records

Tissue data need additional context that imaging filenames alone cannot express. The accompanying SOP describes how orientation and a reference surface support the positional relationship between neighboring sections used for multiple laboratory measurements. MEA recordings and IHC slides may require different acquisition-specific file structures, so the authoritative specimen-to-acquisition relationship is kept in controlled allocation records rather than assumed from path names. Pelkonen et al. describe a related hippocampal MEA implementation (DOI: 10.1002/epi4.70204).

Histology and IHC naming retains anatomical origin, laboratory or specimen allocation label, stain, imaging mode, and tissue position where recorded. MEA recordings retain protocol, anatomy, spatial interval, and postoperative session where used. These are project-specific conventions inspired by applicable data standards; preserve native acquisition bundles and verify the associated specimen records.

```
# IHC (illustrative laboratory label)
sub-EXAMPLE_lhc-LabA_stain-Nissl_BF_p0-p20_p120-140.vsi
# MEA (illustrative protocol label)
sub-EXAMPLE-YYYY-MM-DD_ses-D01_lctx_MEA-ProtocolX_p600-p1200/
sub-EXAMPLE-YYYY-MM-DD_ses-D07_lctx_MEA-ProtocolX_p600-p1200/
# Standardized MEA representation (local convention)
sub-EXAMPLE_ses-D01_lctx-MEA-ProtocolX_p600-p1200_slice01_.h5
```

Use the native format and companion files for patch clamp, organotypic culture, electron microscopy, and calcium imaging; retain preparation and acquisition context, specimen allocation, and applicable QC. Record the interpretation of positional tokens from the relevant specimen and allocation records.

### 6. Modality-agnostic documentation: Media, Notes, and photogrammetry

Media/, Notes/, and PolyCam/ preserve documentation shared across modalities and laboratories. These source and provenance records describe tissue transportation, pathology and dissection, orientation, slicing, allocation, and subsequent acquisitions. Their availability and folder depth vary by participant and surgical event.

#### 6.1 Media/ and shared tissue-handling records

Photographs and videos of tissue dissection are organized in Media/pathology/ where used; Media/slicing/ and Media/transportation/ document the corresponding procedures. Other recordings may reside directly in Media/. Filenames combine the participant and surgery-date prefix with recorded anatomy, piece or capture label, and recording description. Preserve original spelling, capitalization, and filename order.

```
sourcedata/sub-EXAMPLE-YYYY-MM-DD/Media/
  pathology/
  slicing/
  transportation/
```

Representative filename patterns (synthetic prefixes):

```
sub-EXAMPLE-YYYY-MM-DD_Left_Amyg_N1_sliced_ruler_LABELS.JPG
sub-EXAMPLE-YYYY-MM-DD_Left_Cortex_N2_sliced_ruler.JPG
sub-EXAMPLE-YYYY-MM-DD_left-temporal-amygdala_N1_cutting.MOV
sub-EXAMPLE-YYYY-MM-DD_left-temporal-cortex_N2_slices_zoom_labels.JPG
sub-EXAMPLE-YYYY-MM-DD_left-temporal-hippocampus_N1_slices_ruler.JPG
```

Anatomical labels and recording descriptors may differ across acquisitions. Piece and capture labels (e.g., N1/N2) refer to the associated specimen records, which establish their physical interpretation.

#### 6.2 Notes/ and cross-modal documentation

Notes/ contains surgical, pathology, tissue-allocation, acquisition, processing, QC, and review records that may support multiple modalities. Examples include structured spreadsheets, review presentations, reports, and images. Retain the source context and applicable access restrictions; these records are not automatically releasable.

```
sourcedata/sub-EXAMPLE-YYYY-MM-DD/Notes/
  sub-EXAMPLE-YYYY-MM-DD_Notes-OR.xlsx
  sub-EXAMPLE-YYYY-MM-DD_Notes-pathology-unit.xlsx
  sub-EXAMPLE-YYYY-MM-DD_Notes-Samples.xlsx
  sub-EXAMPLE-YYYY-MM-DD_Notes-histology.xlsx
  sub-EXAMPLE-YYYY-MM-DD_Notes-MEA.xlsx
  sub-EXAMPLE-YYYY-MM-DD_Notes-exvivoMRI.xlsx
  sub-EXAMPLE-YYYY-MM-DD_Notes-EM.xlsx
  sub-EXAMPLE-YYYY-MM-DD_Notes-LookupTables.xlsx
  sub-EXAMPLE-YYYY-MM-DD_Notes-review_overall.pptx
```

#### 6.3 Provenance and access

Link media and notes to the participant and surgical event, tissue region, parent specimen, physical section, and downstream acquisition as applicable. Participant and surgery-date prefixes support organization but do not replace verified specimen- and section-level linkage. Source photographs, videos, clinical reports, allocation records, and embedded metadata remain controlled; public resources contain only disclosure-reviewed specifications and synthetic examples.

#### 6.4 Whole-specimen photogrammetry (PolyCam)

Whole resected specimen captures are organized under PolyCam/ in the participant/surgical-event source directory, separately from ex vivo MRI-specific media. Exported GLB models and MP4 videos retain the recorded anatomical and piece labels. Preserve original capture files and export context where available.

```
sourcedata/sub-EXAMPLE-YYYY-MM-DD/PolyCam/
  sub-EXAMPLE-YYYY-MM-DD_lctx_N1.glb
  sub-EXAMPLE-YYYY-MM-DD_lhc_N2.mp4
```

Record the parent specimen, orientation, tissue state, capture/export date where available, and relationships to associated images or acquisitions. The allocation record defines the meaning of piece labels. Naming and folder depth vary across captures. Ex vivo MRI-specific Media/fixed_tissue/, Media/fresh_tissue/, and Media/polycam/ document the pieces selected for imaging (Section 5.1).

### 7. Tissue allocation and cross-modal provenance

The minimum allocation record contains the parent specimen, anatomical source and side, orientation/reference surface, slice or section label, ordering, position interval and units when available, thickness, subdivision, assigned modality, acquisition/session reference, processing status, and exceptions. The shared reference plane is defined at tissue division between participating laboratories under the clinical-to-laboratory SOP. The associated allocation record establishes the sign convention and orientation; signs alone do not establish anatomical or laboratory assignment.

**Table 5. Synthetic tissue-allocation examples.**

| Parent specimen | Slice/section | Position and orientation | Assigned assay | Status |
| --- | --- | --- | --- | --- |
| **SPECIMEN-EXAMPLE** | SLICE-A | 600-1200 µm relative to shared plane | MEA | Synthetic |
| **SPECIMEN-EXAMPLE** | SLICE-B | 1200-1400 µm relative to shared plane | IHC | Synthetic |

Consent and release checks are governed by the controlled procedures. Physical allocation records, specimen-specific positions, and patient-linked cross-modal joins remain restricted. Distinguish physical allocation, acquisition, technical QC, linkage verification, and analytical eligibility.

### 8. Sequencing, spatial transcriptomics, and proteomics

Shared molecular runs retain their batch-level or instrument-native structure. Participant- or sample-level processing outputs remain connected to the contributing batch, library, section, and parent specimen through controlled records. Storage is modality-specific; the logical source tree identifies data domains rather than a universal deployment layout.

The documented single-nucleus workflow uses 10x Genomics Chromium GEM-X 3′ v4, Cell Ranger, and sequencing on Illumina NovaSeq X Plus or MGI DNBseq-T7. Spatial assays use the 10x Genomics Xenium Analyzer with Xenium Prime 5K and a custom add-on panel. Downstream workflows include nf-core and Python. Record the platform, software/reference or panel version, filtering, and QC applicable to each acquisition; workflow implementations may vary by batch.

**Table 6. Molecular acquisition and processing organization.**

| Data layer | Organization and representation | Provenance |
| --- | --- | --- |
| **snRNA-seq source** | Provider-delivered FASTQ bundles, generally organized by library/well; provider report and MD5 checksums. | Sequencing run, library, source specimen, and participant linkage. |
| **snRNA-seq standardized/processed data** | nf-core/scrnaseq batch outputs: raw and filtered per-library count matrices, combined H5AD matrix, and controlled sample sheet. | Processing version, reference, library/batch, filtering, and QC. |
| **snRNA-seq derivatives** | Analysis-specific projects with data/, code/, output/, and figures/. | Input matrices, workflow/environment versions, and processing steps. |
| **Xenium source** | Native 10x instrument output per tissue section; instrument run/section/time naming retained. | Section, assay run, native metadata, and controlled sample identity. |
| **Xenium processed data and derivatives** | Native H5, Parquet, and Zarr representations; analysis projects with config/, code/, and output/ for each step. | Panel, software, parameters, QC, and matching snRNA-seq sample where relevant. |
| **Proteomics** | Batch-level instrument sources and quantitative outputs; modality-specific organization. | Batch-to-sample manifest, acquisition and processing parameters, analytical outputs, and QC. |

#### 8.1 Controlled linkage structure

For each sequencing batch, a controlled sample sheet links library identifiers to participants and source tissue (hippocampus, cortex, or amygdala). Xenium sections retain native section identifiers; a controlled crosswalk links corresponding spatial and single-nucleus samples, with a separate mapping to the project participant identifiers. Keep shared runs at batch level and retain sample-level lineage in processed outputs. Cross-assay joins must be verified against these records, not inferred from filenames or participant membership alone.

Public schemas contain field definitions and workflow logic, with synthetic records only. The actual sample sheets, cross-assay joins, and participant mappings remain controlled.

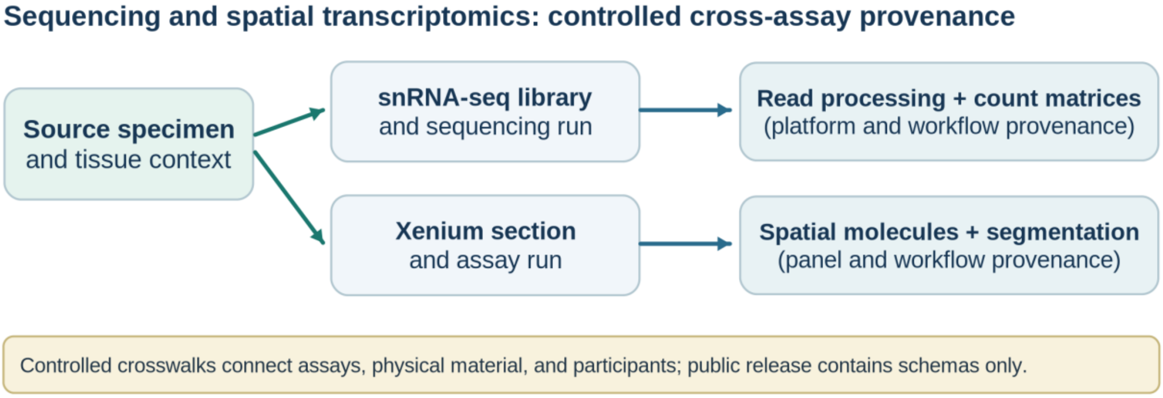


**Figure 4.** Sequencing and spatial-transcriptomics provenance across shared source material and assay-specific records.

#### 8.2 Core metadata and modality-specific extensions

**Table 7. Molecular metadata and disclosure boundaries.**

| Group | Example fields for a controlled record | Public release treatment |
| --- | --- | --- |
| **Biological material** | Sample identity, parent specimen, tissue source, preparation protocol | Publish field definitions only. |
| **Sequencing/library** | Library identity, assay, platform, chemistry, run, sequencing configuration | Publish generic metadata specification; omit real record-level identifiers. |
| **Xenium section** | Section identity, slide/run, panel version, tissue orientation/region | Publish definitions and synthetic examples only. |
| **Processing** | Software, versions, reference genome or panel, parameters, output type | Publish generic workflow/specification where releasable. |
| **Quality control** | Library/section QC metrics, review status, failure reasons | Publish aggregate summaries where disclosure review permits; no actual join keys. |
| **Cross-assay linkage** | snRNA-to-Xenium and assay-to-specimen correspondence | Controlled crosswalk; not public. |

### 9. Metadata, processing provenance, and quality control

Document the origin, acquisition context, transformation, and quality of each data object. Record acquisition performed, source file deposited, provenance linked, technical QC performed/passed, and eligible for analysis as distinct states. Automated checks are complemented by human verification at ambiguous transitions.

**Table 8. Core metadata and provenance requirements.**

| Data object | Core metadata and provenance |
| --- | --- |
| **MRI and microscopy** | Source DICOM/native file, orientation, reference image, sequence, voxel/pixel sizes and units, conversion rule, software version, QC. |

| Data object | Core metadata and provenance |
| --- | --- |
| **Manual lesion masks** | Reference T1-weighted image and run, diagnostic session, supporting FLAIR and postoperative MRI where used, segmentation software and version, delineation date, reference image geometry, transformation history, and QC status. Record whether postoperative MRI informed delineation. |
| **IHC / tissue** | Specimen and section, laterality, orientation, stain, objective, magnification, reference plane, section thickness, QC. |
| **MEA / patch clamp** | Slice allocation, electrode/channel map, sampling rate, medium and temperature, stimulation, software, run/protocol, QC. |
| **Sequencing and molecular** | Batch and library/section IDs (restricted), panel/reference, provider report, sample sheet, analysis version, instrument and analytical QC. |
| **Computational derivatives** | Input manifest, script and version, parameter/configuration, container/environment, run/log ID, checksums where available, output and QC. |

For microscopy, retain applicable acquisition optics, spatial units, sample preparation, staining, section thickness, and transformation metadata. Field names and data types are validated against the applicable specification before claiming formal BIDS compliance. Restrict instrument and infrastructure identifiers where required.

#### 9.1 Semantic interoperability: OPD and AHS

The OPD and AHS serve complementary purposes. The OPD preserves the meaning and context of local source variables; the AHS defines a common analytical representation for selected cross-cohort comparisons. The AHS is derived through documented mappings, not by overwriting source values. Neither dictionary substitutes for controlled participant-, acquisition-, specimen-, or assay-level linkage records.

**Table 9. Complementary semantic documentation resources.**

| Resource | Scope | Implementation and disclosure |
| --- | --- | --- |
| **Operational Project Dictionary (OPD)** | Source-system variable definitions, local codes/categories, units, clinical context, verification status, and access/disclosure restrictions. | Maintain source definitions and original values; record source-system provenance and definition changes. Controlled operational records remain internal. |
| **Analysis-oriented Harmonization Schema (AHS)** | 42-variable cross-cohort schema: common variable definitions, mappings, categories, units, and derivation rules. | Map source variables to explicit analytical definitions. Version mappings and derivation rules; document non-equivalent or unavailable source information. Public release contains definitions and mappings only. |

Harmonization records identify the source definition, target definition, mapping or derivation rule, units/categories, applicable version, and verification status. Where source information is unavailable, ambiguous, or not equivalent to the target definition, record the limitation rather than infer equivalence. Retain the source values and mapping version so that analytical representations can be reproduced.

#### 9.2 Computational lifecycle

Computational provenance extends across approved institutional and complementary national computing environments. Record the execution environment, inputs, software versions, configurations, run status, outputs, and QC. Avoid unnecessary copies; retain essential outputs and reproducibility records in approved persistent storage before temporary allocations expire. Detailed access, backup, transfer, and security procedures remain internal.

### 10. Disclosure, controlled access, and responsibilities

The public specification separates reusable methods and structures from the controlled records that populate them.

**Table 10. Disclosure boundary.**

| Publicly shareable after review | Kept in controlled research environments |
| --- | --- |
| **Data-layer descriptions, generic naming patterns, and synthetic file trees** | Real participant identifiers or consistent cross-publication codes |
| **Field-level schemas, definitions, non-sensitive templates, and workflow descriptions** | Participant-to-clinical/surgical links, exact event dates, and source crosswalks |
| **Generic provenance diagrams and software/workflow version descriptions** | Tissue allocation logs, specimen photographs, and patient-linked coordinates |
| **Aggregate modality coverage after disclosure review** | Individual modality combinations, sequencing sample sheets, and assay crosswalks |
| **Public code or sanitized configurations where licensed and approved** | Protected data, credentials, infrastructure configuration, and controlled DPP |

The surgical subcohort is small relative to the larger EpiBiomarker cohort, and its participants may contribute to several papers. Combining consistent participant codes with published clinical, pathological, temporal, and tissue-specific details can increase reidentification risk. For that reason, actual pseudonymous participant codes and participant-level cross-modal linkage tables are not published. Access requests, where appropriate, are handled by the relevant institutional process and are not granted through this DOP or a GitHub repository. Publication safeguards include age categorization for individual cases and withholding persistent participant identifiers and exact clinical dates. Aggregate outputs, derivatives, and models require disclosure review; categorization or pseudonymization alone does not establish anonymization.

#### 10.1 Roles and responsibilities

**Table 11. Functional responsibilities within the RDM framework.**

| Role | Responsibility |
| --- | --- |
| **Clinical data custodian** | Clinical information, consent verification, and authorized data release. |
| **Modality leads** | Acquisition, specimen documentation, modality-specific metadata, and QC. |
| **RDM custodians** | Repository organization, linkage, semantic interoperability, provenance, workflow documentation, and maintenance of RDM specifications. |
| **Research infrastructure providers** | Approved storage, computation, and service-specific security arrangements. |
| **PIs and institutional data controllers** | Authorization, governance, resources, disclosure, and retention decisions. |
| **Public repository maintainers** | Versioning, documentation, release review, and archival deposition of approved resources. |

Roles may overlap within an institution. The responsible RDM custodian or modality lead coordinates clarification of the organizational, metadata, and provenance requirements. Public repository maintainers handle specification updates; research-data access requests follow the relevant institutional process.

### 11. Maintenance, versioning, and release requirements

The public DOP is maintained as a versioned technical specification at https://github.com/Epibiomarker-Brain/rdm-framework. Each release includes a version, date, change summary, and contributor attribution. Approved releases are archived as immutable snapshots in a persistent repository such as Zenodo, with the corresponding GitHub tag and DOI recorded in citation metadata. Non-sensitive dataset discovery metadata may be published through Fairdata under the project DMP.

Release verification covers synthetic examples and absence of protected linkage information; disclosure review of figures, metadata, and configurations; accurate description of modality-specific implementation; and appropriate authorship, authorization, and licensing. Public updates do not modify controlled clinical or laboratory source records. Documentation and code are distributed under their applicable approved licenses.

### 12. Related publications and specifications


Kyyriäinen, J., et al. (2026). Multimodal approach to characterize surgically removed epileptogenic zone from patients with focal drug-resistant epilepsy: From operating room to wet lab. Epilepsia Open, 11(1), 347-362. https://doi.org/10.1002/epi4.70174

Pelkonen, A., et al. (2026). Microelectrode array scaled for human hippocampal slices. Epilepsia Open, 11(3), 777-786. https://doi.org/10.1002/epi4.70204

Brain Imaging Data Structure (BIDS) specification: https://bids-specification.readthedocs.io/

EpiBiomarker-Brain RDM framework and companion resources: https://github.com/Epibiomarker-Brain/rdm-framework
